# Dual-Enzyme Nanomotors Cross and Remodel the Vitreoretinal Interface to Support Intravitreal mRNA-LNP Delivery within the Retina

**DOI:** 10.64898/2026.11.26.769474

**Authors:** Juan C. Fraire, Vasileios Toulis, Kaat De Clerck, Weiran Li, Carles Prado-Morales, Ainhoa G. Caelles, David Esporrín-Ubieto, Silvia Pujals, Florencia Lezcano, Amàlia Fosch-Tena, Karen Peynshaert, Gemma Marfany, Katrien Remaut, Samuel Sánchez

## Abstract

Intravitreal delivery is an attractive route for retinal gene therapy, but the vitreous and inner limiting membrane restrict how non-viral vectors access and distribute cargo within the retina. Here we report biodegradable dual-enzyme PLGA nanomotors (Col/Ur NMs), co-functionalized with collagenase and urease, that act as active modulators of the vitreoretinal interface to support intravitreal mRNA-loaded lipid nanoparticle (LNP) delivery. NMs combine urease-dependent fuel responsiveness with collagenase-mediated matrix remodeling, enhancing transport in collagen-rich and vitreous environments. In the presence of urea, they displayed fuel-dependent motion and enhanced spreading in bovine vitreous explants. In bovine vitreoretinal explants, fuel-activated NMs accumulated at and crossed the inner limiting membrane (ILM), generating localized discontinuities of the barrier, whereas urease-only and collagenase-only systems failed to efficiently cross the barrier. In mouse, intravitreal administration resulted in nanomotor penetration beyond the ILM, without widespread acute cell death, progressive long-term inflammation, or measurable photoreceptor degeneration after 30 days. Co-administration with GFP mRNA-loaded LNPs preserved LNP stability and resulted in transgene expression in the inner retina and ganglion cell layer. These findings establish enzyme-powered NMs as active barrier-modulating adjuvants for spatially controlled intravitreal non-viral gene delivery.

## INTRODUCTION

Gene therapy offers an unprecedented opportunity to treat inherited and acquired ocular diseases by delivering therapeutic genes to correct genetic defects or modulate disease pathways. The eye is particularly well-suited for gene therapy due to its immune-privileged nature, small anatomical size, and accessibility for local administration.^[1]^ The approval of voretigene neparvovec (Luxturna) for *RPE65*-associated retinal dystrophy has demonstrated the potential of genetic treatments and inspired further efforts to develop similar therapies for other rare diseases, such as Leber hereditary optic neuropathy (LHON) and dominant optic atrophy (DOA).^[2]^ Among the available delivery platforms, viral vectors, particularly adeno-associated viruses (AAVs), have been widely used due to their high transduction efficiency and ability to provide long-term gene expression.^[3]^ AAV-mediated gene therapy has shown promise in targeting retinal cells and preserving vision in preclinical and clinical models.^[4]^ However, despite these advantages, viral vectors face critical limitations, including small cargo capacity, immunogenicity, and manufacturing challenges, which have hindered their widespread adoption in clinical practice.^[5]^

To address these limitations, non-viral vectors have been explored as alternative delivery systems, offering greater cargo flexibility, reduced immunogenicity, and scalable production.^[6]^ Among them, lipid nanoparticles (LNPs) have emerged as particularly attractive platforms for ocular gene manipulation because they can encapsulate mRNA, siRNA, DNA, and gene-editing cargos, making them relevant to a broad range of inherited and acquired ocular disorders.^[7]^ Nevertheless, the translation of LNPs to intravitreal retinal delivery remains constrained by inefficient transport through the vitreous and, especially, across the inner limiting membrane (ILM).^[8–10]^ Unlike subretinal injections, intravitreal administration is less invasive and more clinically accessible, but retinal penetration of non-viral systems remains poor because the ILM acts as a dense extracellular matrix barrier enriched in collagen IV, laminin, and associated glycoproteins.^[8,9]^ Recent work has further reinforced the idea that the ILM is not merely one barrier among many, but a dominant bottleneck for intravitreal gene delivery.^[11]^ In fact, *ex vivo* large-animal studies suggest that negatively charged carriers above roughly 10–25 nm are effectively excluded from passive passage across the ILM, underscoring why clinically relevant gene carriers struggle to access the neural retina after intravitreal injection.^[6,8]^ This is particularly important in the context of LNP-based gene delivery, where therapeutic success will depend not only on cargo design and endosomal escape, but also on achieving reliable access beyond the vitreoretinal interface.^[6]^

Because of this barrier, combination strategies in which a gene-delivery vector is paired with a barrier-modulating intervention are becoming increasingly attractive. LNP-based nucleic acid therapies are already being discussed in combination with orthogonal treatment modalities for complex ocular diseases.^[7]^ However, enzymatic remodeling of the vitreous and vitreoretinal interface must be approached carefully, because enzymatic degradation can liquefy the vitreous, alter its dynamic mechanical properties, and increase intravitreal nanoparticle mobility in ways that may also affect biodistribution and pharmacokinetics.^[12]^ These considerations highlight the need for approaches that localize enzymatic activity and minimize uncontrolled tissue-wide degradation.

In parallel, nanomotor-based ocular delivery has demonstrated that active transport can help navigate posterior eye barriers, within a broader field increasingly focused on enabling nanomotor operation in complex biological environments and translation toward feasible in vivo biomedical applications.^[13,14]^ Enzyme-powered nanomotors (NMs) enhance transport in viscous biological media and,^[15–17]^ in the eye, magnetically actuated micropropellers^[18–20]^ and light-driven nanorobots^[21]^ have demonstrated penetration through the vitreous humor. More recently, ultrasmall glucose-powered chemotactic nanorobots actively crossed the vitreous barrier and reached retinal tissues *in vivo*, highlighting the promise of autonomous ocular nanorobotics for retinal applications.^[22]^ Nevertheless, most reported systems address transport through the vitreous rather than controlled remodeling of the ILM, or rely on external actuation and highly specialized setups that may complicate translation. Advanced nanotechnological systems are now beginning to merge enzymatic barrier modulation with improved spatial control. Collagenase-functionalized inorganic microparticles have recently been shown to locally open the ILM and facilitate the transport of passive nanoparticles (NPs) into retinal tissue,^[23]^ while collagenase-modified polydopamine NPs demonstrated a more biocompatible and potentially more clinically translatable strategy for enzymatic vitreolysis.^[24]^ Here, we build on these advances by integrating active motion and localized collagenase-mediated ILM remodeling in a single biodegradable platform. Specifically, we developed dual-enzyme NMs based on poly(lactic-co-glycolic acid) (PLGA) NPs functionalized with collagenase (Col) and urease (Ur) to form dual enzyme NMs (Col/Ur PLGA NMs). These NMs are designed to overcome the vitreous and ILM barriers after intravitreal administration, thereby improving retinal access (Figure 1a). The structure and working principle of the Col/Ur PLGA NMs is shown in Figure 1b and 1c, where collagenase enables localized matrix remodeling and urease-driven urea hydrolysis promotes active motion through the vitreous. This strategy enables NMs to actively accumulate at the vitreoretinal interface and create controlled permissive paths across the ILM, thereby enhancing the retinal availability of co-administered LNPs. In this way, the NMs act as active barrier modulators rather than as the payload carrier itself, opening a path toward non-viral intravitreal combination therapies for retinal gene delivery.

**Figure 1.**
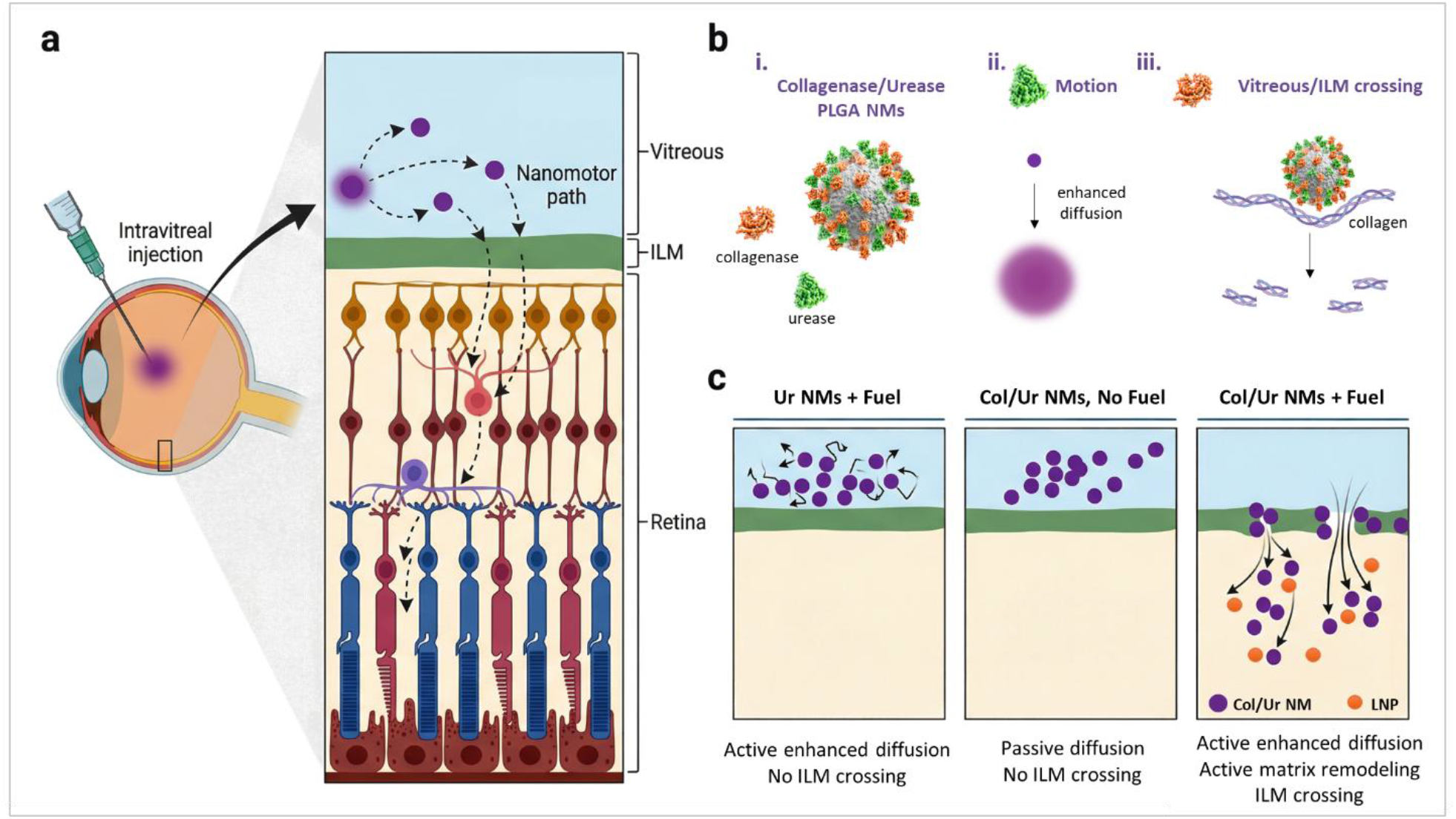
**Dual-enzyme nanomotors remodel the vitreoretinal interface to enable intravitreal LNP delivery beyond the ILM**. a) Schematic of intravitreal administration and the main transport barriers, including the vitreous and the inner limiting membrane (ILM). b) Mechanism of Col/Ur PLGA nanomotors (NMs): (i) PLGA NMs co-functionalized with collagenase (Col) and urease (Ur). In the presence of urea (fuel), (ii) urease-driven activity enhances NM transport through the vitreous, while (iii) collagenase locally remodels collagen-rich matrices at the vitreoretinal interface, inducing partial ILM permeabilization/degradation. Collagenase has a dual effect on the local degradation of collagen: it enhances diffusion in the vitreous by local degradation of the vitreous mesh and induces partial degradation of the ILM. c) Conceptual comparison of experimental conditions: urease-only NMs (Ur NMs) in the presence of urea and Col/Ur NMs without urea remain diffusion-limited and do not promote ILM crossing, whereas Col/Ur NMs + urea promote ILM crossing and facilitate LNP penetration beyond the vitreous–ILM barrier.

## RESULTS

### Design and Characterization of Dual-Enzyme NMs

Col/Ur PLGA NMs were synthesized using a layer-by-layer functionalization approach (Figure 2a). First, PLGA NPs were coated with polyethyleneimine (PEI) to provide a positive surface charge, facilitating enzyme conjugation via glutaraldehyde crosslinking. Collagenase and urease were then covalently attached, resulting in stable and enzymatically active NMs. Dynamic light scattering (DLS) measurements revealed a hydrodynamic diameter of 234 ± 10 nm for Col/Ur PLGA NMs, with a polydispersity index (PDI) of 0.22 ± 0.04, indicating a homogeneous size distribution (Figure 2b). Zeta potential analysis confirmed a surface charge of −9.7 ± 0.6 mV, this negative surface potential is consistent with previous reports describing a reduction or shift toward negative zeta-potential values following the functionalization of nanomaterials with collagenase^[25]^ or urease,^[26]^ and indicates moderate colloidal stability in physiological conditions. Direct stochastic optical reconstruction microscopy (dSTORM) confirmed the successful co-localization of both enzymes on individual NPs (Figure 2c). Col/Ur NMs functionalized with 20% of Alexa Fluor 488 labeled urease and 20% of Cyanine5 labeled collagenase are shown in Figure 2ci, with a single NM depicted in the zoom-in panel (cii). The quantification of the number of enzymes was performed by considering the percentage of functionalized enzyme and the quantification of the number of localizations per individual labeled enzyme (See Materials and Methods Section and Figure S1 in the Supporting Information). Two-color dSTORM yielded estimated mean surface loadings of 292 ± 26 collagenase molecules and 21 ± 3 urease molecules per particle (Figure 2ciii). The ratio of these mean values corresponds to approximately 14 collagenase molecules per urease molecule, or 93 mol% collagenase and 7 mol% urease among the two surface-associated enzymes. Each enzyme was used at the same concentration during functionalization of the dual-enzyme particles and the corresponding single-enzyme comparator. Next, to assess the enzymatic function of the dual-enzyme system (Col/Ur NMs), we quantified both collagen degradation and urea hydrolysis. Fluorescently labeled collagen IV substrates showed that collagenase activity was significantly higher in the presence of 300 mM urea than in its absence (Figure 2di), indicating that urease catalysis positively influences collagen degradation. A plausible explanation is that urea hydrolysis by urease generates a local alkaline microenvironment around the NMs, which may favor collagenase activity^[27]^ and/or increase the susceptibility of collagen IV to enzymatic cleavage.^[24]^ In contrast, urease activity measurements showed no significant differences between Col/Ur NMs and urease-only NMs (Ur NMs) under the same conditions (Figure 2dii).

**Figure 2.**
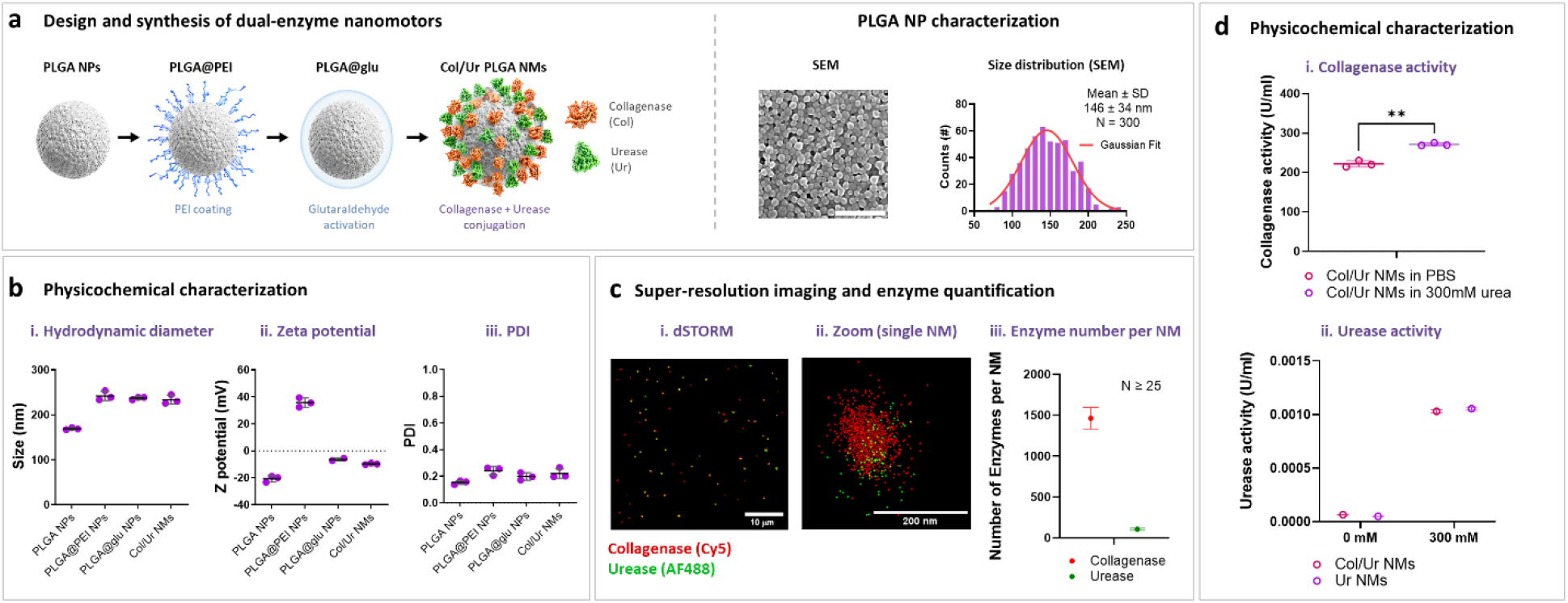
Design and synthesis of dual enzyme collagenase/urease PLGA nanomotors (Col/Ur PLGA NMs). a) Representative SEM image of PLGA NPs and size distribution of PLGA NPs determined by SEM analysis of 300 NPs. The scale bar represents 400 nm. For the NM’s synthesis, PLGA NPs were first coated with polyethyleneimine (PEI) to obtain PLGA@PEI, followed by activation of the amine groups by glutaraldehyde to form PLGA@glu, after which they were co-incubated in the presence of collagenase (5 mg/mL) and urease (3 mg/mL) to finally form Col/Ur PLGA NMs. b) Physicochemical characterization of Col/Ur NMs and the different synthetic steps by (i) dynamic light scattering, (ii) zeta-potential analysis, and (iii) PDI. c) (i) Col/Ur NMs dSTORM image, (ii) zoom in on a single NM showing both enzymes: collagenase (red - Cyanine5) and urease (green – Alexa Fluor 488), and (iii) number of enzymes per NP (at least 25 NPs were analyzed). d) Enzymatic activity of (i) collagenase on Col/Ur NMs in PBS in the absence and presence of 300 mM urea, and (ii) urease on Col/Ur NMs and Ur NMs in the absence and presence of urea. While urease activity was comparable between Col/Ur NMs and Ur NMs, collagenase activity significantly increased in the presence of urea, suggesting that urease-generated local chemical changes enhance collagen degradation. Statistical significance (t-test): **p = 0.0031; N = 3.

After a detailed structural characterization of the Col/Ur NMs, we next investigated their motion behavior by optical microscopy to determine whether the particles displayed urease-driven motion at two scales. We tracked individual particles to quantify their diffusion (Figure S2a) and monitored the spreading of particle populations over time (Figure S2b). To this end, the trajectories of individual NMs were recorded and analyzed in PBS in the absence and presence of 300 mM urea (Figure S2ai–ii, Supporting Information). Particle tracking was performed using an in-house-developed Python script implementing the open-source trackpy algorithm,^[28]^ to calculate the mean squared displacement (MSD) as a function of time under both conditions (Figure S2aiii). In both cases, the MSD increased linearly with time, consistent with a diffusive regime, but with a steeper slope in the presence of urea, indicating enhanced diffusion. Accordingly, the diffusion coefficients obtained from linear fitting of the MSD curves (Figure S2aiv) showed a significant increase in the presence of fuel, reaching 1.4 ± 0.3 µm²/s at 300 mM urea, corresponding to a 48% increase compared with the urea-free condition. These results confirm that the Col/Ur NMs exhibit fuel-dependent motion, supporting their classification as active NMs rather than passive enzyme-functionalized NPs. For comparison, we quantified urease loading on Ur NMs by dSTORM (Figure S3a) and tracked these particles under the same urea-free and urea-containing conditions (Figure S3b).

We then evaluated the collective dynamics of Col/Ur NMs by monitoring the *in vitro* swarming behavior using optical microscopy (Figure S2b). For these experiments, a 2 µL drop of Col/Ur NMs dispersion (0.02 mg) was placed at the center of a Petri dish containing 3 mL of either PBS (control) or 300 mM urea in PBS. In the absence of urea, the particles displayed limited spreading, consistent with slow diffusion and progressive sedimentation. In contrast, in the presence of urea, the Col/Ur NMs exhibited clear collective spreading behavior, leading to rapid expansion and covering the entire field of view in less than 20 s, consistent with collective phenomena previously described for chemically and enzymatically powered nanomotor populations.^[15,26,29,30]^ Altogether, these results demonstrate that Col/Ur NMs display both fuel-dependent enhanced diffusion at the single-particle level and collective motion at the population level, which are key hallmarks of nanomotor behavior.

### Enhanced Diffusion of Dual-Enzyme NMs in Vitreous Models

The first barrier encountered upon intravitreal administration is the vitreous body. Prior to experiments that evaluate effective crossings of the ILM, we proceeded to quantify nanomotor transport in a physiologically relevant matrix by performing rheological measurements of collagen degradation (Figure 3ai) and *ex vivo* diffusion experiments in bovine vitreous explants (Figure 3aii). On the one hand, we quantified the collagen-remodeling capacity of Col/Ur NMs using type I collagen as a model substrate (Figure 3b). After 24 h incubation, the collagen solution exhibited a pronounced reduction in viscosity across the tested shear-rate range compared with untreated collagen, indicating enzymatic disruption of the collagen network. As expected, free collagenase produced the strongest decrease in viscosity, while Col/Ur NMs induced a significant but more moderate reduction, consistent with enzyme immobilization and localized activity at the nanomotor surface (Figure 3b,i–ii). This reduction in apparent viscosity supports a matrix-softening mechanism that can facilitate nanomotor displacement through collagen-rich environments. On the other hand, we evaluated the effect of urease-driven propulsion in vitreous explants (Figure 3c). In these experiments, fluorescent Col/Ur PLGA NMs were injected into intact vitreous, and spreading was monitored by 30-min time-lapse fluorescence imaging. In PBS (0 mM urea), Col/Ur NMs remained largely diffusion-limited, showing minimal expansion over 30 min (Figure 3c). In contrast, addition of 300 mM urea increased the area covered by Col/Ur NMs at 30 min by 3.8-fold relative to the urea-free condition (Figure 3c). To assess whether collagenase functionalization alone could account for this increase, we included PLGA nanoparticles bearing collagenase as their sole surface enzyme (Col NPs). dSTORM imaging confirmed the presence of collagenase on individual Col NPs and provided an estimate of the number of enzyme molecules per particle (Figure S4a). In the presence of 300 mM urea, neither Col NPs nor Ur NMs reproduced the extent of spreading observed with Col/Ur NMs (Figure 3c). Together with the reduction in collagen viscosity observed in Figure 3b, these results support a contribution of both collagenase-mediated matrix remodeling and urease-dependent mobility to the enhanced spreading of Col/Ur NMs in the vitreous.

**Figure 3.**
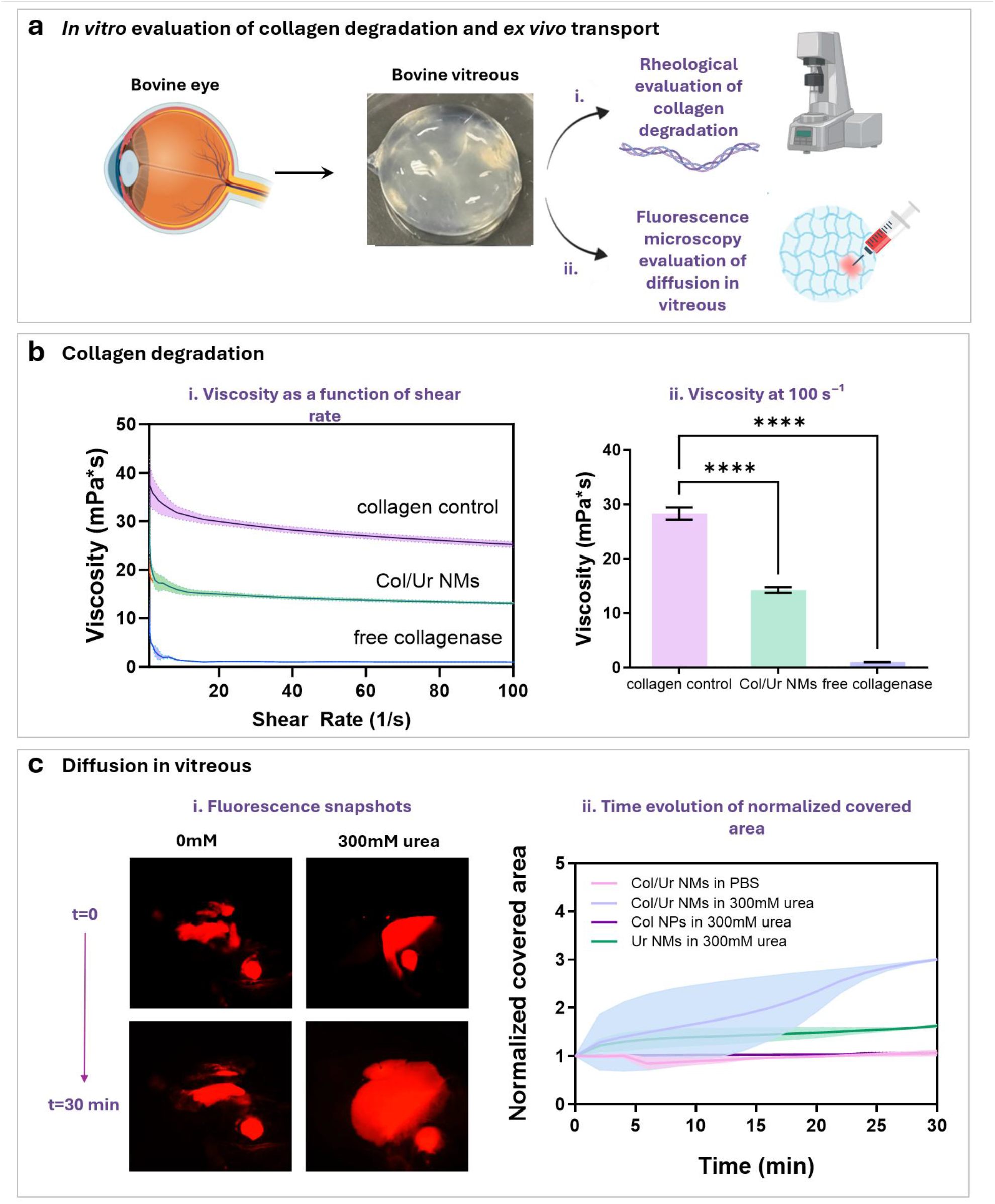
*In vitro* quantification of collagen degradation and *ex vivo* vitreous transport by dual-enzyme NMs. a) Schematic of *ex vivo* assays: (i) type I collagen used as a model substrate to evaluate enzymatic collagen remodeling by Col/Ur PLGA NMs; (ii) bovine vitreous explants used to quantify intravitreal diffusion following injection of fluorescent NMs. b) Collagen viscosity after 24 h incubation: (i) viscosity as a function of shear rate for collagen control, collagen incubated with Col/Ur NMs (0.9 mg/mL), and collagen incubated with free collagenase; (ii) extracted viscosity at a shear rate of 100 s⁻¹ showing statistical differences among groups (****P < 0.0001; N = 3). c) *Ex vivo* diffusion in bovine vitreous: (i) representative fluorescence snapshots of Col/Ur NMs in PBS (0 mM urea) or PBS + 300 mM urea at t = 0 and 30 min; (ii) time evolution of normalized covered area for Col/Ur NMs in PBS, Col/Ur NMs in 300 mM urea, and control conditions (Col NPs + 300 mM urea; Ur NMs + 300 mM urea). N = 2.

### Dual-Enzyme NMs Cross the ILM and Enter the Retina *Ex Vivo*

To directly evaluate the ability of Col/Ur PLGA NMs to penetrate the ILM and enter the retina, we performed *ex vivo* experiments using bovine vitreoretinal explants. Fluorescently labeled NMs (Cy5-loaded PLGA core) were injected into the vitreous compartment, incubated for 24 h, and the tissue was then cryosectioned and stained to resolve the vitreoretinal interface (Figure 4a). Collagen IV immunostaining was used to delineate the ILM (and vascular basement membranes), while Hoechst counterstaining of nuclei identified the retinal cell layers. This workflow allowed us to directly assess NM localization relative to the ILM and the inner retina. Figure 4b shows representative cryosection images of retinal explants following nanomotor administration at 0.5 mg/mL, comparing different conditions to assess the impact of enzymatic activity and fuel presence. In the absence of urea, Col/Ur PLGA NMs primarily accumulated at the ILM with little to no penetration into deeper retinal layers. This suggests that while collagenase can interact with the ILM, its effect alone is not sufficient to fully disrupt the barrier. We next examined whether increasing NM concentration enhanced ILM crossing. At 0.9 mg/mL, urea-free Col/Ur NMs remained largely confined to the vitreous (Figure 4ci), whereas the presence of urea enabled not only increased accumulation at the ILM but also signal within the retinal section (Figure 4cii and Figure S5a). Interestingly, even at the highest concentration, when urease-only NMs (Ur NMs) were evaluated in the presence of urea they failed to cross the ILM, further confirming that propulsion alone does not enable penetration (Figure S3c). In contrast, when both enzymes were functional (Col/Ur PLGA NMs) and fuel was provided, significant penetration beyond the ILM into the retina was observed.

**Figure 4.**
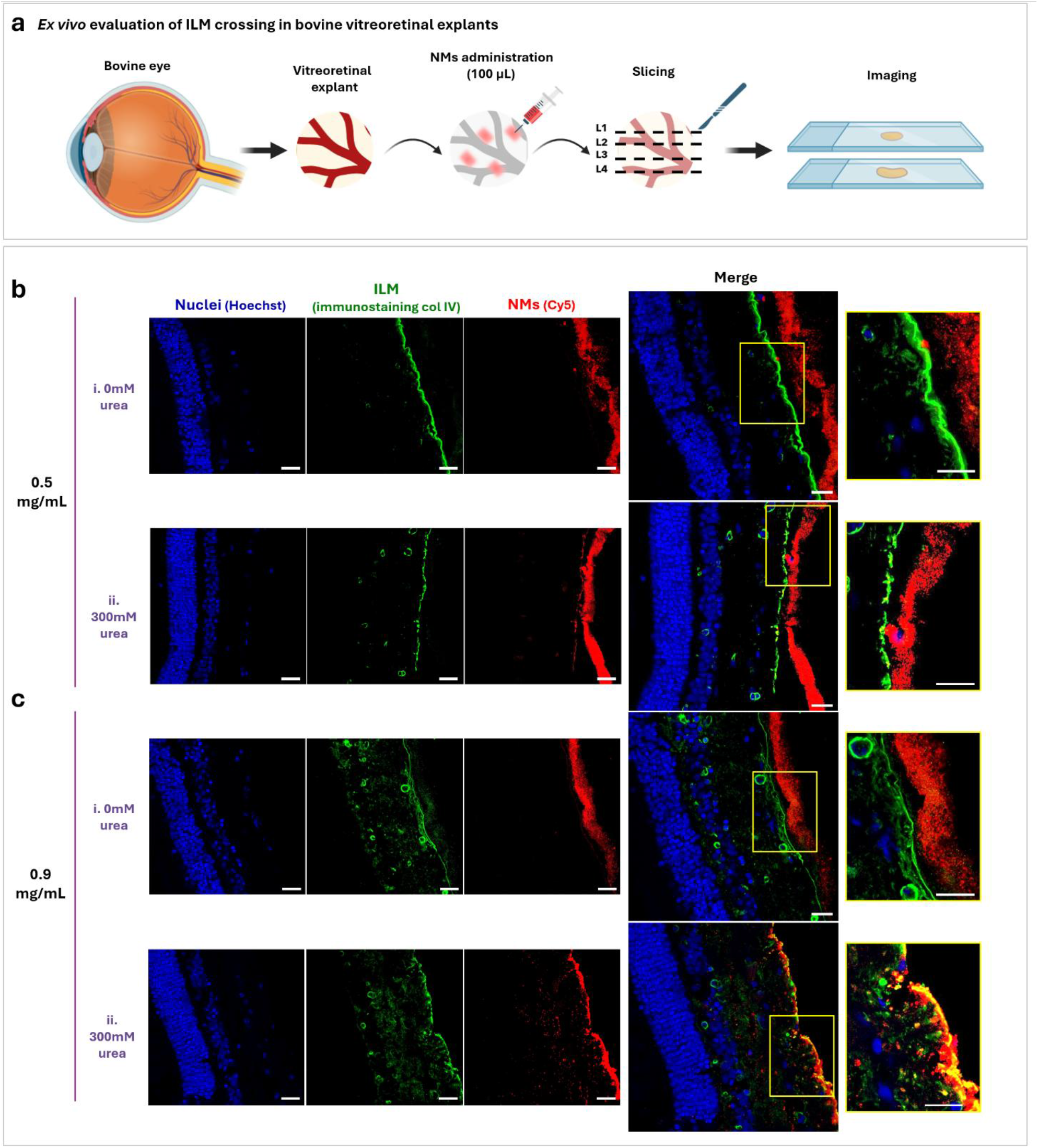
*Ex vivo* characterization of the ILM crossing capabilities of Col/Ur NMs in bovine vitreoretinal explants. a) Workflow applied for cryosectioning of the retina and cryosection imaging, and representative cryosection images of bovine retinal explants after administration of Col/Ur NMs. NMs were administered by injection of 100 μL at a concentration of b) 0.5 mg/mL and c) 0.9 mg/mL, in the presence of (i) 0 mM urea or (ii) 300 mM urea in PBS. Cryosections were stained with Hoechst to visualize the nuclei (blue), immunostained for Collagen IV (green) to show the ILM as well as retinal blood vessels. NMs were prepared by encapsulating Cy5 in the PLGA core to make them fluorescent (red). Scale bars, 20 μm.

To quantify how efficiently NMs traverse the vitreoretinal interface after intravitreal administration, we performed a region-resolved fluorescence analysis on cryosectioned bovine vitreoretinal explants. The ILM was delineated by collagen IV immunostaining, providing a robust anatomical landmark to separate the tissue into three compartments—vitreous side, ILM-adjacent boundary, and retina—while Hoechst staining defined the retinal cell layers (Figure 5ai). Building on these markers, we implemented an automated segmentation (Figure 5aii) that uses the collagen IV signal to define the ILM boundary and assigns nanomotor fluorescence to three predefined regions of interest corresponding to the retinal compartment (ROI1), the ILM/interface region (ROI2), and the vitreous compartment (ROI3). We quantified the fraction of nanomotor signal localized in each compartment for Col/Ur PLGA NMs at two administered concentrations (0.5 and 0.9 mg/mL) in the absence or presence of urea (0 mM vs 300 mM; Figure 5b). At an effective concentration of 0.5 mg/mL and 0 mM urea, nanomotor fluorescence was predominantly confined to the vitreous/ILM region with minimal signal detected within the retina, consistent with diffusion-limited retention at the barrier. In sharp contrast, supplying 300 mM urea shifted the distribution, with a significantly larger fraction of nanomotor signal detected at the ILM. This redistribution toward the retinal tissue was markedly more pronounced at an effective NM concentration of 0.9 mg/mL, where fuel activation not only increased the overall accumulation at the ILM, but also enhanced signal redistribution from the particles into the retinal tissue. Importantly, at 0.9 mg/mL Col/Ur NMs with 300 mM urea, the retinal compartment accounted for the largest fraction of detected Cy5 fluorescence within the signal-positive cryosections (Figure 5bii), indicating that the successful overcoming of both the vitreous and ILM barriers. The same quantitative analysis was applied to single-function controls to evaluate any synergistic effect between propulsion and matrix remodeling. In both cases, urease-only NMs supplied with urea (Ur NMs + urea; Figure S3ci) remained largely ILM-localized with negligible retinal signal, indicating that fuel-driven activity/propulsion alone is insufficient to drive ILM traversal; similarly, collagenase-presenting Col NPs with urea (Col NPs + urea; Figure S4bi) did not reproduce the robust retinal redistribution observed for fuel-activated Col/Ur NMs, indicating that passive collagenase presentation without the dual-enzyme, fuel-activated behavior does not yield comparable retinal entry. The distribution pattern quantified in Figure 5bii is more clearly appreciated and further corroborated in Figure 5c, where contrast-inverted fluorescence images reveal that, in the presence of 300 mM urea, particle signal is frequently detected beyond the dashed ILM boundary within the retinal compartment, rather than remaining predominantly confined to the vitreous-facing side. High-magnification images shown in Figure 5d further support this observation, where representative cryosections provide visual evidence of the retinal access of Cy5-labeled Col/Ur NMs dispersed within the retinal layers (highlighted in the yellow zoomed view and yellow arrows). NMs also accumulate densely along the vitreoretinal boundary, where their signal aligns with the collagen IV-positive ILM and reveals discrete pore-like discontinuities in the membrane architecture (pink zoom, pink arrows), supporting the formation of localized entry paths across the vitreoretinal barrier.

**Figure 5.**
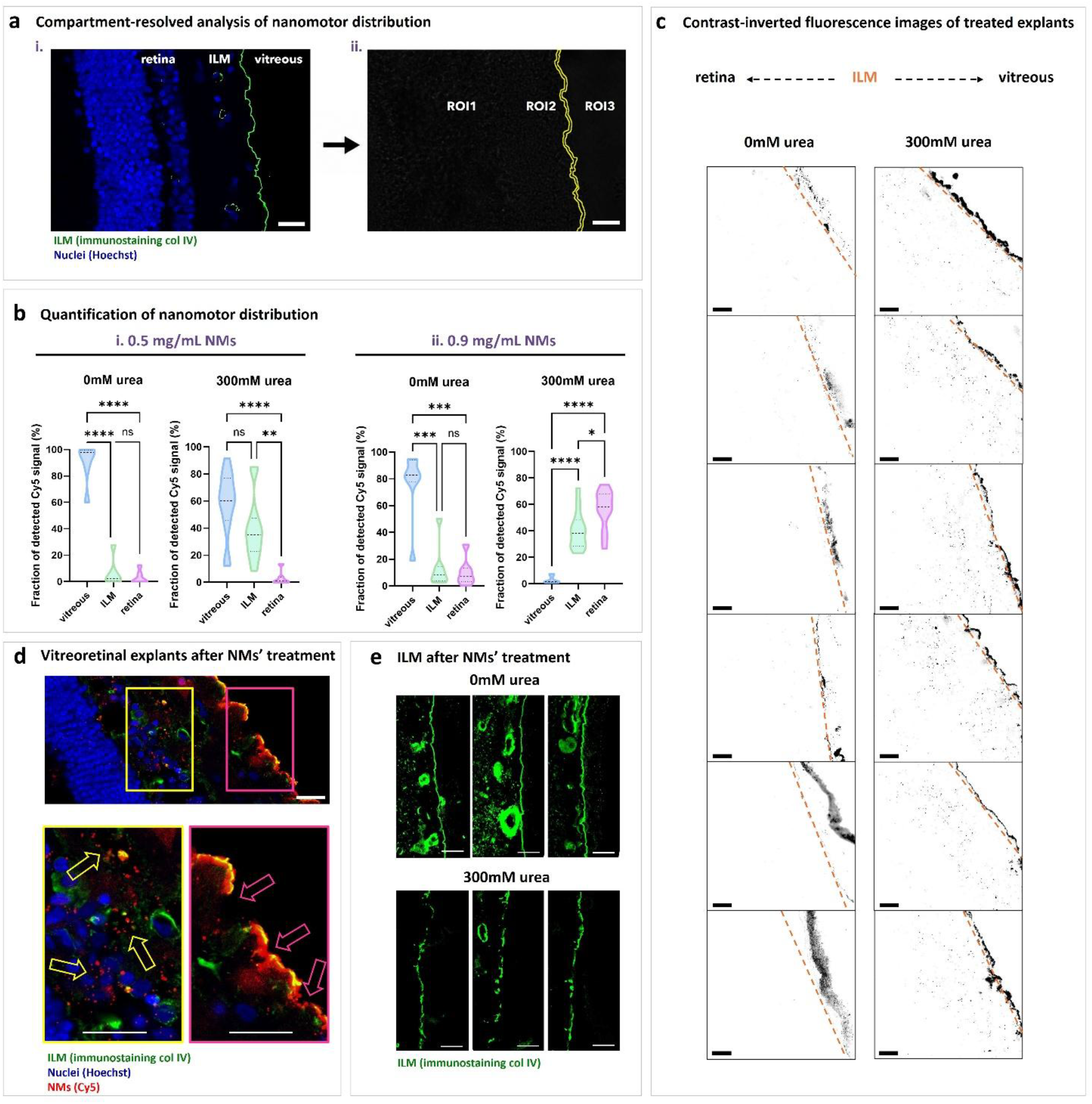
Quantification of the retinal distribution of Col/Ur NMs in bovine vitreoretinal explants 24 h post-IVT injection. a) Compartment-resolved analysis of nanomotor distribution in cryosections. (i) The explant was divided into three regions—retina, ILM/interface, and vitreous—using Collagen IV immunostaining to define the ILM and Hoechst staining to identify retinal nuclei. (ii) These markers were used for computational detection of the ILM boundary and automated assignment of nanomotor fluorescence to three ROIs corresponding to the retinal compartment (ROI1), ILM/interface region (ROI2), and vitreous compartment (ROI3). b) Quantification of nanomotor distribution in the absence or presence of 300 mM urea in PBS for injections performed at (i) 0.5 mg/mL and (ii) 0.9 mg/mL (N > 20 cryosections). Percentages represent the distribution of detected Cy5 fluorescence across compartments within signal-positive cryosections. Statistical significance was assessed by two-way ANOVA with multiple comparisons (*p < 0.05, **p < 0.01, ***p < 0.001, ****p < 0.0001). c) Representative contrast-inverted fluorescence images (Cy5 channel) of bovine vitreoretinal cryosections after administration of Col/Ur NMs (0.9 mg/mL) in PBS containing 0 or 300 mM urea. The orange dashed line marks the ILM boundary, separating the retinal compartment (left) from the vitreous side (right). d) Representative cryosection image of bovine vitreoretinal explants after administration of Cy5-labeled Col/Ur NMs at 0.9 mg/mL in the presence of 300 mM urea in PBS. Cryosections were stained with Hoechst to visualize nuclei (blue) and immunostained for Collagen IV (green) to visualize the ILM and retinal blood vessels. NMs are shown in red. The pink zoom highlights strong nanomotor accumulation along the vitreoretinal boundary together with localized pore-like discontinuities/remodeling of the ILM (pink hollow arrows). The yellow zoom shows nanomotor signal within the retinal compartment (yellow hollow arrows). e) Representative Collagen IV channel images of bovine vitreoretinal explants after administration of Col/Ur NMs at 0.9 mg/mL in the presence of 0 or 300 mM urea in PBS, showing clear discontinuous ILM staining pattern under fuel-activated conditions. Scale bars, 20 μm.

Because ILM crossing should correlate with changes in barrier integrity at the vitreoretinal interface, we next assessed ILM continuity directly through collagen IV staining following exposure to Col/Ur NMs (Figure 5e). Under urea-free conditions (0 mM), the collagen IV signal typically presents as a continuous boundary along the vitreoretinal interface. Under fuel-activated conditions (300 mM urea), the collagen IV signal more frequently exhibits localized discontinuities/reduced continuity in regions, consistent with localized ILM remodeling/permeabilization rather than global tissue disruption. Notably, these ILM remodeling features are not reproduced by the single-function controls, Ur NMs + urea (Figure S3cii) and Col NPs + urea (Figure S4bii).

### Dual-Enzyme NMs Induce Localized ILM Remodeling without Detectable Long-Term Photoreceptor Degeneration *In Vivo*

Having established in bovine vitreoretinal explants that fuel-activated Col/Ur NMs accumulate at the vitreoretinal interface, generate localized discontinuities in the collagen IV-positive ILM, and redistribute beyond the ILM into the retinal compartment, we next evaluated whether this crossing phenotype could also be detected *in vivo*. This validation was important because, although bovine explants provide a stringent and anatomically relevant model of the vitreoretinal interface,^[6,8]^ they do not reproduce the dynamic environment of the living eye, including fluid turnover, clearance mechanisms, and retinal tissue responses.^[8]^ We therefore validated these findings *in vivo* in a mouse model, where the formulation encounters intact ocular barriers together with physiological fluid dynamics and clearance routes that are absent from static explants.^[31,32]^ Despite the much smaller and faster-clearing murine vitreous,^[32]^ *in vivo* mouse studies are essential to determine whether the barrier-modulating effects observed *ex vivo* persist under dynamic conditions and to assess acute and longer-term ocular safety, retinal structure, and visual function.^[33]^ To address this, mouse retinas were collected after intravitreal administration and analyzed at two timepoints: at 48 h for evaluation of acute effects and at 30 days to elucidate any long-term sequelae of the treatment (Figure 6a). This workflow enabled parallel assessment of *in vivo* NM crossing, retinal architecture, cell death, inflammatory response, and persistence of ILM remodeling. Note that *in vivo*, the injection volume was reduced from 100 µL *ex vivo* in bovine eyes to 1 µL in mice to match the markedly smaller murine vitreous cavity (≈4.4 ± 0.7 µL) and to remain within the commonly accepted maximum intravitreal injection volume for the mouse eye.^[34]^ Figure 6b shows representative confocal images of mouse retinal cryosections 48 h after treatment. In sections from uninjected and PBS-treated eyes, the laminin-positive ILM appeared continuous, and no discrete Cy5-positive spots were detected in the retinal tissue (Figure 6bi,ii). In eyes treated with Cy5-labelled Col/Ur NMs and 300 mM urea, discrete Cy5-positive spots were visible on the retinal side of the ILM, adjacent to the localized discontinuities indicated by the white arrows (Figure 6biii). We attribute this retinal fluorescence to the presence of Cy5-labelled Col/Ur NMs, as no comparable signal was detected in either control group under the same imaging conditions. To examine whether this distribution was associated with the ILM remodeling observed *ex vivo*, we assessed ILM integrity by laminin staining (Figure S6a). To directly connect these NM crossing observations at 48 h post-treatment *in vivo* with the barrier-remodeling mechanism identified *ex vivo*, we analyzed in detail the ILM integrity by laminin staining (Figure S6a). The continuous ILM signal observed in PBS-treated retinas (Figure S6ai) became markedly disrupted after administration of urea alone (Figure S6aii), whereas retinas treated with freshly mixed Col/Ur NMs in the presence of urea displayed instead a more spatially restricted pattern characterized by discrete hole-like discontinuities along the vitreoretinal boundary (Figure S6aiii). This distinction is important because the urea-only condition and the fuel-activated Col/Ur NM condition are not biologically equivalent, even though they involve a priori the same effective urea concentration. In the nanomotor formulation, urea acts as a substrate for urease and is therefore dynamically consumed while generating local reaction products and microenvironmental changes at the nanomotor surface, which in turn are expected to modulate collagenase activity and spatially confine the remodeling process. In line with this interpretation, the *in vivo* phenotype produced by Col/Ur NMs + urea closely mirrors the *ex vivo* collagen IV observations in bovine explants, where fuel-activated NMs generated localized discontinuities and pore-like features at the ILM while promoting retinal entry, rather than the broader loss of continuity seen after urea exposure alone.

**Figure 6.**
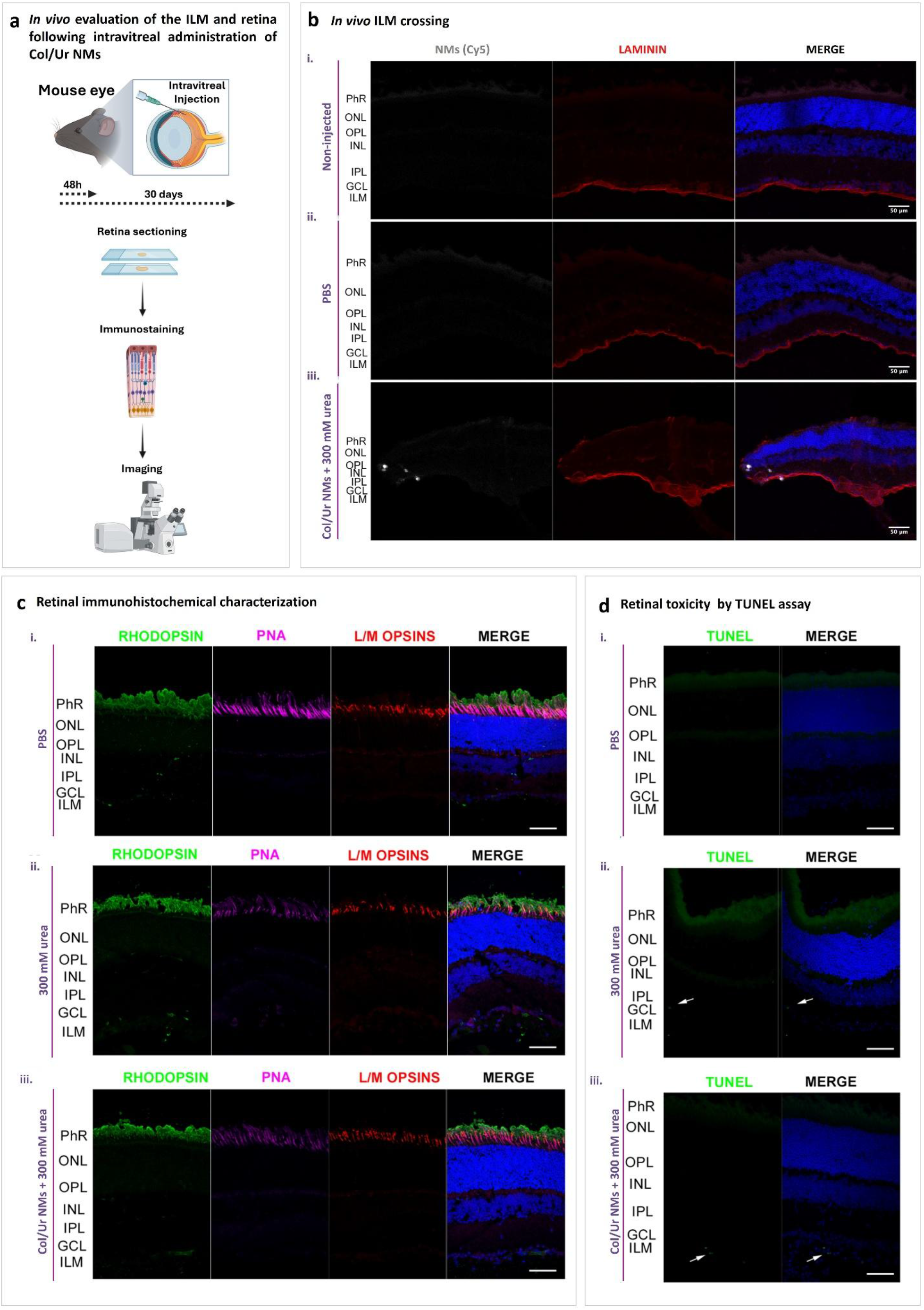
***In vivo* characterization of ILM remodeling, nanomotor penetration, and retinal response after 48 h of intravitreal administration of Col/Ur NMs.** a) Workflow for *in vivo* evaluation of Col/Ur NMs after intravitreal administration in mouse retinas. Retinas were collected at 48 h and 30 days post-treatment for cryosectioning and immunohistochemical analysis. b) Representative confocal cryosections of mouse retinas 48 h after treatment. Laminin staining (red) was used to visualize the ILM, while Cy5-labeled Col/Ur NMs are shown in white/gray. Compared with (i) non-injected and (ii) PBS-treated controls, (iii) retinas treated with 1 mg/mL Col/Ur NMs in the presence of 300 mM urea in PBS showed penetration of dye-labeled NMs beyond the vitreoretinal interface into the retinal tissue. c) Immunohistochemistry of rhodopsin (green, rods), PNA (magenta, cones), and L/M cone opsins (red) showed preserved retinal organization 48 h after administration of PBS (i), 300 mM urea in PBS (ii), and 1 mg/mL Col/Ur NMs in the presence of 300 mM urea in PBS (iii). No major structural alterations of the photoreceptor layers were observed. d) TUNEL assay showing limited acute retinal toxicity after treatment. Sparse apoptotic cells (green, white arrows) were observed after administration of 300 mM urea in PBS (ii) and after treatment with 1 mg/mL Col/Ur NMs in the presence of 300 mM urea in PBS (iii), while PBS-treated retinas (i) showed negligible signal. In all images, nuclei were counterstained with DAPI (blue). Scale bar: 50 μm. PhR – photoreceptor outer segment; ONL – outer nuclear layer; OPL – outer plexiform layer; INL – inner nuclear layer; IPL – inner plexiform layer; GCL – ganglion cell layer; ILM – inner limiting membrane.

We then assessed whether this *in vivo* ILM-crossing event was associated with retinal alterations as an acute response. As shown in Figure 6c, immunostaining for rhodopsin, PNA, and L/M cone opsins showed preserved organization of the photoreceptor compartment after treatment with PBS, urea alone, or Col/Ur NMs in the presence of urea (Figure 6c). Rod and cone markers remained well defined, and no evident disruption of retinal cell lamination was observed at this early time point. TUNEL analysis further indicated that the treatment did not induce widespread cell death (Figure 6d). While PBS-treated retinas showed negligible apoptotic signal, sparse TUNEL-positive cells were detected in fuel-containing conditions, including urea alone and Col/Ur NMs + urea. Of note, these isolated cell-death events occur close to the ganglion cell layer where the NMs have entered, probably as a neighborhood effect, but very far apart from photoreceptor cells, thus indicating a limited acute stress response, consistent with localized ILM remodeling occurring in the absence of major short-term retinal cytotoxicity. We then evaluated the inflammatory counterpart of this acute remodeling event (Figure S6b). Although both urea alone and Col/Ur NMs + urea induced only a mild increase in GFAP and IBA-1 relative to PBS, the overall retinal structure remained preserved (Figure 6c) and TUNEL-positive cells remained almost negligible (Figure 6d), indicating that formation of these localized ILM openings is not accompanied by acute tissue damage.

Next, we assessed whether these treatment-induced changes persisted over time or instead evolved into delayed retinal damage by evaluating the effect at 30 days post-treatment. Figure 7a shows that retinas exposed to Col/Ur NMs in the presence of 300 mM urea still display hole-like regions indicated by the white arrows. This finding indicates that the remodeling of the vitreoretinal interface is not merely transient but remains detectable for at least one month after treatment. In other words, the barrier-opening effect suggested *ex vivo* and confirmed *in vivo* leaves a persistent structural footprint at the ILM. In addition, and similarly as in the case of the analysis performed at 48 h post-treatment shown in Figure S6b, we evaluated whether this persistent ILM remodeling is associated with long-term inflammation. In PBS-treated retinas (Figure 7bi), GFAP and IBA-1 signals remained low, whereas retinas treated with Col/Ur NMs + urea (Figure 7bii) suggested that the inflammatory response diminished rather than progressed relative to the 48-h time point, arguing against an escalating chronic toxicity. Most importantly, the long-term structural integrity of the photoreceptor compartment was unaffected and remained preserved as shown in Figure 7c. Staining for rhodopsin, PNA, and L/M cone opsins revealed no obvious alterations in photoreceptor organization 30 days after treatment. The accompanying quantification further supports this qualitative observation: neither ONL thickness nor the number of ONL nuclei showed detectable reduction in treated retinas relative to controls. These data strongly suggest that persistent ILM remodeling induced by Col/Ur NMs does not lead to any detectable long-term photoreceptor degeneration under the tested conditions.

**Figure 7.**
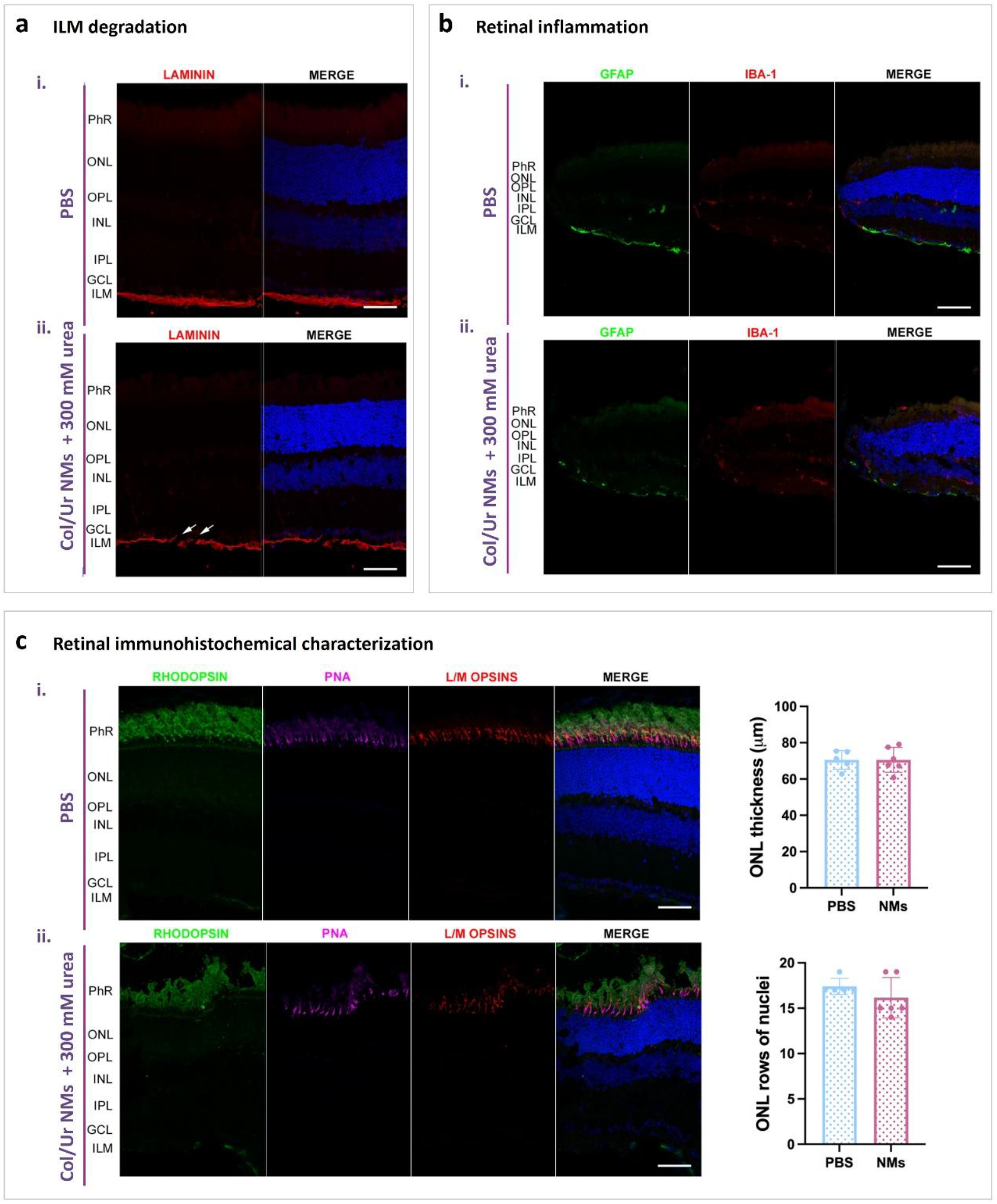
***In vivo* characterization of the ILM degradation capabilities of Col/Ur NMs, inflammatory response, and retinal remodeling in mouse retinas (30 days after treatment).** a) Representative immunofluorescent images of Laminin (red, staining ILM) after administration of PBS (i, negative control) and 1 mg/mL Col/Ur NMs in the presence of 300 mM urea in PBS (ii), showing thinning and generation of holes in ILM (white arrows) without further structural variations 30 days after intravitreal injection of Col/Ur NMs and urea. b) Slightly increased inflammation levels (but diminished compared to the reaction at 48 h) after administration of 1 mg/mL Col/Ur NMs in the presence of 300 mM urea in PBS (ii), as shown by GFAP (macroglia, in green) and IBA-1 (microglia, in red) staining. c) Immunohistochemistry of rhodopsin (green, labeling rods), PNA (magenta, labeling cones), and L/M cone opsins (red). No structural alterations are observed in the treated retinas, neither in the thickness nor number of photoreceptors ONL nuclei. In all images, cell nuclei were counterstained with DAPI (blue). Scale bar 50 μm. PhR – photoreceptor outer segment, ONL - outer nuclear layer, OPL – outer plexiform layer, INL – inner nuclear layer, IPL – inner plexiform layer, GCL – ganglion cell layer, ILM – inner limiting membrane.

### Co-Administration of Dual-Enzyme NMs and mRNA-Loaded LNPs for Retinal Transfection

### In Vivo

To extend the barrier-modulating capacity of Col/Ur NMs toward a gene-delivery setting, we next evaluated their co-administration with LNPs encapsulating a reporter mRNA encoding GFP. The rationale of this combination approach is summarized in Figure 8a. In the presence of urea, Col/Ur NMs are expected to display enhanced transport through the vitreous as a result of urease-driven local chemical gradients, while the collagenase immobilized at their surface promotes localized remodeling of collagen-rich structures at the vitreoretinal interface (Figure 8ai). In this configuration, the NMs are not designed to act as gene carriers themselves, but rather as active modulators of the ILM, generating spatially restricted discontinuities that may facilitate access of co-administered delivery systems to the retina. In parallel, GFP mRNA-loaded LNPs serve as the gene-delivery component of the combination strategy, enabling reporter expression after retinal uptake and intracellular release of the mRNA payload (Figure 8aii). The proposed working model is therefore based on functional cooperation between both components: Col/Ur NMs increase retinal accessibility at the vitreoretinal interface, whereas LNPs provide the transfection machinery required for GFP expression in retinal cells (Figure 8aiii).

**Figure 8.**
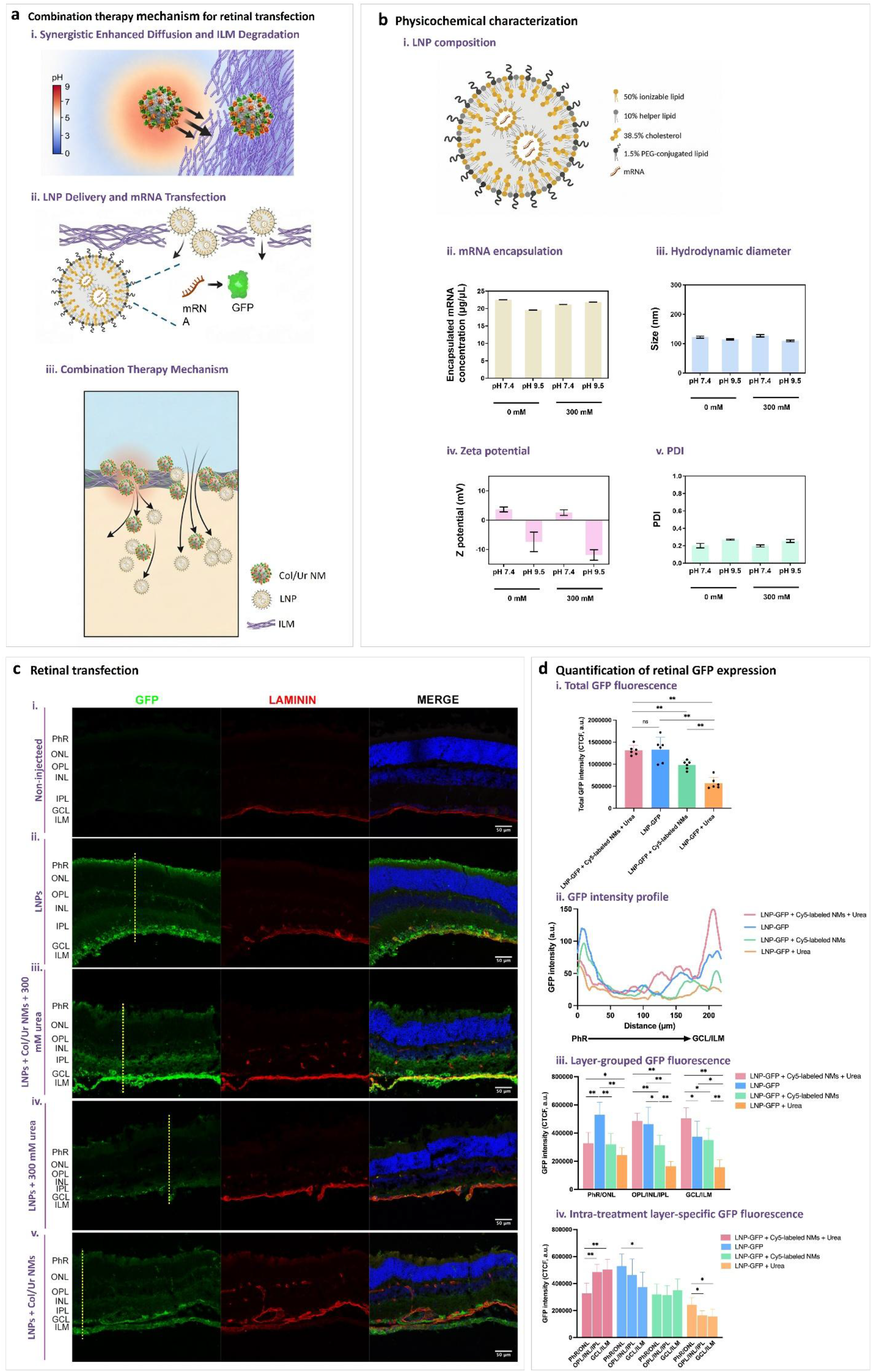
Co-administration of Col/Ur NMs and GFP mRNA-loaded LNPs alters the spatial distribution of retinal transfection *in vivo*. a) Proposed mechanism of combination therapy between Col/Ur NMs and GFP mRNA-loaded LNPs after intravitreal co-administration. (i) In the presence of urea, Col/Ur NMs display enhanced transport through the vitreous together with localized collagenase-mediated remodeling of the ILM. (ii) GFP mRNA-loaded LNPs act as the gene-delivery component and enable reporter expression after retinal uptake. (iii) Combined administration of Col/Ur NMs and GFP-LNPs increases retinal accessibility and promotes enhanced transfection beyond the vitreoretinal barrier. b) Physicochemical characterization of GFP mRNA-loaded LNPs under nanomotor-activation conditions. (i) Schematic representation of the LNP formulation prepared by microfluidic mixing using C12-200:DSPC:cholesterol:DMG-PEG2000 at 50:10:38.5:1.5 molar ratio, encapsulating CleanCap® GFP mRNA at N/P = 6. LNPs were characterized at pH 7.4 and pH 9.5 in the absence or presence of 300 mM urea. (ii) Encapsulated mRNA concentration measured by Quant-iT™ RiboGreen® assay. DLS characterization showing (iii) Hydrodynamic diameter, (iv) zeta potential and (v) polydispersity index of the LNPs under the indicated conditions. Data in b(ii–v) are shown as mean ± SD, N = 3. c) Representative confocal cryosections from (i) uninjected control eyes and (ii–v) eyes collected 48 h after intravitreal injection of the indicated formulations: (ii) GFP mRNA-loaded LNPs, (iii) GFP mRNA-loaded LNPs combined with Cy5-labeled Col/Ur NMs and 300 mM urea, (iv) GFP mRNA-loaded LNPs with 300 mM urea, and (v) GFP mRNA-loaded LNPs combined with Cy5-labeled Col/Ur NMs without urea. GFP expression is shown in green as a reporter of retinal transfection, laminin staining is shown in red to delineate the ILM, and nuclei are counterstained with DAPI in blue. Yellow dashed lines indicate the retinal trajectories used to generate the GFP fluorescence intensity profiles shown in d(ii). d) Quantification of retinal GFP expression after intravitreal treatment. (i) Total retinal GFP fluorescence did not differ significantly between eyes receiving GFP-LNPs alone and those receiving GFP-LNPs with Col/Ur NMs and urea. (ii) GFP fluorescence intensity profiles along the retinal depth, measured from the photoreceptor side toward the GCL/ILM region using the line scans indicated in c. These profiles illustrate the spatial distribution of GFP signal across the retinal thickness and were generated from the representative dashed-line regions shown in c. (iii) Layer-grouped GFP fluorescence quantification comparing the different treatment conditions within each retinal region: PhR/ONL, OPL/INL/IPL and GCL/ILM. (iv) Intra-treatment layer-specific GFP fluorescence analysis comparing GFP signal among the different retinal regions within each experimental condition. Data in d(i,iii,iv) are shown as mean ± SD with individual eye-level biological replicates, N = 6 eyes from 3 mice per group. Statistical significance was determined by non-parametric Mann-Whitney test. ns, not significant; *P < 0.05; **P < 0.01. Scale bars: 50 μm. PhR, photoreceptor region; ONL, outer nuclear layer; OPL, outer plexiform layer; INL, inner nuclear layer; IPL, inner plexiform layer; GCL, ganglion cell layer; ILM, inner limiting membrane.

Before assessing this concept *in vivo*, we first examined whether the chemical environment required for NM activation could compromise LNP integrity. This was particularly important because the co-administration conditions involve 300 mM urea and because urease activity may locally shift the pH toward more basic values. The formulation was therefore characterized under conditions selected to bracket physiological and catalytically altered environments, namely pH 7.4 and pH 9.5, in the absence or presence of 300 mM urea. As shown schematically in Figure 8bi, LNPs were prepared by microfluidic mixing using C12-200, DSPC, cholesterol and DMG-PEG2000 at a molar ratio of 50:10:38.5:1.5, encapsulating CleanCap® GFP mRNA at N/P = 6. Encapsulated mRNA concentration remained within a comparable range across the different conditions tested (Figure 8bii), indicating that neither the presence of urea nor exposure to alkaline pH caused a major loss of payload. DLS analysis further showed that the hydrodynamic diameter was maintained in the nanoscale range under all tested conditions, with no evidence of pronounced aggregation, swelling or particle collapse (Figure 8biii). The zeta potential shifted toward more negative values at pH 9.5, consistent with the expected deprotonation of the ionizable lipid under basic conditions, but this behavior was observed both in the absence and presence of urea, indicating that urea did not induce an anomalous surface-charge state (Figure 8biv). Finally, PDI values remained low and comparable among groups, supporting preservation of a relatively narrow size distribution under NM-relevant conditions (Figure 8bv). Together, these results indicate that the LNP formulation remains physicochemically compatible with the urea-containing and alkaline environments associated with Col/Ur NM activation.

We then evaluated whether this combination strategy could modulate retinal transfection *in vivo*, following the intravitreal administration and 48 h retinal collection scheme presented in Figure 6a. Representative confocal cryosections are shown in Figure 8c. Non-injected control retinas showed negligible GFP signal, confirming the specificity of the reporter readout (Figure 8ci). Intravitreal administration of GFP mRNA-loaded LNPs alone resulted in diffuse retinal GFP expression (Figure 8cii), demonstrating that the formulation was able to mediate some transfection after injection. However, the GFP signal was not uniformly distributed along the retinal depth. In the LNP-alone condition, GFP expression was detected across all retinal regions, with most signal toward the outer retina and some additional expression in inner retinal layers. By contrast, co-administration of GFP-LNPs with Cy5-labeled Col/Ur NMs in the presence of urea produced a distinct spatial pattern of GFP expression, with a more pronounced contribution in the inner retina and GCL/ILM region (Figure 8ciii). This distribution was consistent with the proposed role of fuel-activated NMs as local modulators of the vitreoretinal interface. Importantly, the control conditions did not reproduce this pattern. GFP-LNPs administered with urea but without NMs showed reduced retinal GFP expression (Figure 8civ), whereas GFP-LNPs combined with NMs in the absence of urea did not generate the same redistribution of GFP signal observed with the complete activated combination (Figure 8cv). These observations indicate that the effect depends on the combined presence of NMs and fuel, rather than on either component alone.

Quantitative analysis of GFP expression further supported this interpretation (Figure 8d). Total retinal GFP fluorescence did not differ significantly between eyes receiving GFP-LNPs alone and those receiving GFP-LNPs with Col/Ur NMs and urea (Figure 8di). The representative line scans showed a stronger GFP signal toward the GCL/ILM region following co-administration (Figure 8dii). Compared with LNPs alone, the complete combination produced a different fluorescence profile, with enhanced signal toward the inner retinal side and GCL/ILM region. Thus, the principal outcome was not only the detection of GFP expression after co-administration, but also the distribution of that expression within the retina.

We next quantified GFP fluorescence within each retinal region to assess this spatial pattern across eyes (Figure 8diii). The layer-resolved analysis further clarified how the combination strategy affected not only the magnitude of retinal transfection, but also its anatomical distribution. This analysis showed that the complete combination of GFP-LNPs, Col/Ur NMs and urea produced a stronger GFP signal in the inner retinal compartment, particularly in the GCL/ILM region, than the control conditions in which either NMs or urea were omitted. Thus, the enhanced signal was specifically associated with the activated NM condition and was most evident at the retinal interface directly exposed to the intravitreal formulation. In parallel, Figure 8div analyzed how GFP fluorescence was distributed across retinal regions within each individual treatment condition. This complementary analysis showed that LNPs alone were able to induce GFP expression, but with a different distribution across the retina. By contrast, when LNPs were co-administered with fuel-activated Col/Ur NMs, the GFP signal became preferentially enriched toward the inner retina, especially the GCL/ILM region. Therefore, co-administration of GFP-LNPs with Col/Ur NMs and urea shifted the distribution of the GFP reporter signal toward the GCL/ILM region (Figure 8dii–iv). Together with the observed ILM remodeling, this redistribution supports a role for Col/Ur NMs as local barrier-modulating adjuvants for intravitreal mRNA-LNP delivery.

## DISCUSSION

LNPs have become attractive candidates for retinal gene therapy because they can deliver diverse nucleic acid cargos and may overcome some limitations of viral vectors, particularly for large or complex genes that exceed AAV packaging capacity.^[7,35]^ However, their use *via* intravitreal administration remains limited. Although this route is less invasive than subretinal injection, LNPs still face major extracellular barriers before reaching the neural retina, especially the vitreous and the ILM. As a result, several LNP-based approaches have shown promise for ocular delivery, but efficient and reproducible access to retinal layers after intravitreal injection remains a key bottleneck.^[35,36]^

One strategy to overcome these barriers is enzymatic remodeling, but the use of soluble enzymes in the eye is difficult to control. Enzymatic degradation can liquefy the vitreous, modify its dynamic mechanical properties, increase nanoparticle mobility, and alter intravitreal biodistribution and pharmacokinetics.^[12]^ Moreover, free collagenase and other vitreolytic enzymes have historically raised safety concerns because their uncontrolled diffusion can lead to retinal toxicity or hemorrhagic events. Immobilization of collagenase on NPs has therefore been proposed to reduce enzyme penetration into the retina. In this direction, collagenase-modified polydopamine NPs represented an important advance toward safer enzymatic vitreolysis, but they were mainly designed to induce vitreous liquefaction and posterior vitreous detachment (PVD) while limiting retinal enzyme penetration, rather than to actively promote carrier crossing through the ILM. In addition, the reported vitreous haze and hemorrhages underline that enzymatic barrier modulation still requires better spatial control.^[24]^ In this context, nano- and micromotors (NMs and MMs) provide a potential added value because active propulsion or external actuation can improve transport through complex biological media.^[37]^ In the eye, previous systems have demonstrated enhanced movement through the vitreous, but their impact on productive retinal delivery has remained limited. The closest example to our approach is the use of collagenase-functionalized active microcolloids, which locally opened the vitreoretinal interface and facilitated passive nanoparticle diffusion. However, that strategy relied on collagenase-modified microparticles and did not demonstrate a combination with LNP-mediated gene expression or a clear shift in transfection profile within the neural retina.^[23]^ Our system addresses this gap by combining two enzymes within a biodegradable PLGA-based NM where urease provides fuel-dependent motion and collagenase remodels collagen-rich structures at the ILM. This positions Col/Ur PLGA NMs as active barrier-modulating adjuvants rather than as gene carriers themselves. Importantly, PLGA-based intravitreal formulations have already been partially evaluated in translational ocular settings, supporting the choice of this polymeric scaffold as a starting point for further development.^[38,39]^ Our data support the need for this dual-enzyme configuration. Col/Ur NMs retained both enzymatic activities, and collagenase activity increased in the presence of urea, suggesting that urease-mediated local chemical changes can enhance collagen remodeling (Figure 2d). Urea also promoted enhanced diffusion and swarming behavior (Figure S2), while the vitreous model showed that efficient spreading required the combined presence of collagenase, urease and fuel (Figure 3). This synergy was further confirmed *ex vivo*, where Col/Ur NMs without urea mainly accumulated at the ILM, whereas fuel-activated Col/Ur NMs crossed the ILM and redistributed into the retinal compartment in a concentration-dependent manner (Figures 4 and 5). The urease-only and collagenase-only controls did not reproduce this behavior (Figures S3 and S4), indicating that neither propulsion nor collagenase presentation alone is sufficient.

The *in vivo* experiments confirmed that this remodeling also occurs under physiological ocular conditions. Fuel-activated Col/Ur NMs were detected beyond the laminin-positive ILM and were associated with localized hole-like discontinuities at the vitreoretinal interface (Figure 6b and Figure S6a). Importantly, this effect was not accompanied by major acute toxicity: retinal organization was preserved, with only sparse TUNEL-positive cells close to the entry point and mild glial/microglial activation at 48 h (Figure 6c,d and Figure S6b). At 30 days, ILM remodeling was still detectable, but inflammation did not progress and retinal structure remained preserved, with no evident reduction in ONL thickness or ONL nuclei (Figure 7). These results suggest that Col/Ur PLGA NMs induce a localized remodeling of the ILM that is sufficient to allow barrier crossing while avoiding measurable short- or long-term retinal degeneration under the tested conditions.

The functional relevance of this remodeling was demonstrated in the combination experiment with GFP mRNA-loaded LNPs (Figure 8). LNPs alone produced detectable GFP expression in the retina, indicating that this formulation can mediate transfection after intravitreal injection, as reported before.^[10]^ However, the expression pattern was distributed differently across retinal layers. Co-administration of GFP-LNPs with Col/Ur NMs and urea did not simply increase total GFP fluorescence over LNPs alone; but resulted in enrichment toward the inner retina and GCL/ILM region (Figure 8c,d). This redistribution was not observed with LNPs + NMs in the absence of urea, and urea alone did not improve the expression profile. Thus, the complete fuel-activated dual-enzyme system is required to modulate productive LNP delivery and redirect the retinal transfection pattern. This conclusion is further supported by additional biological replicates shown in Figure S7, which include extra treated eyes corresponding to the conditions presented in Figure 8c(ii–v). These independent retinal cryosections reproduce the same qualitative trend observed in the representative images of Figure 8c: LNPs alone induced detectable GFP expression, whereas co-administration with fuel-activated Col/Ur NMs produced a more evident GFP signal toward the inner retina and GCL/ILM region. By contrast, the control conditions in which urea was provided without NMs, or NMs were co-administered in the absence of urea, did not show this inner-retina-enriched expression pattern. Therefore, the additional eyes shown in Figure S7 reinforce that the observed spatial modulation of LNP-mediated transfection is reproducible and depends on the complete activated dual-enzyme formulation, rather than on inter-eye variability, urea exposure alone, or passive NM co-administration. This shift toward the GCL is particularly relevant because retinal ganglion cells are the output neurons of the retina and transmit visual information to the brain through the optic nerve.^[40]^ Their degeneration is central to optic neuropathies such as glaucoma, one of the leading causes of irreversible blindness.^[41]^ By enhancing delivery of LNPs toward the inner retina/GCL, Col/Ur PLGA NMs could provide a new strategy to improve mRNA-based combination therapies for diseases involving retinal ganglion cells. Conversely, exploring different LNP composition in this dual system may redirect tropism toward other retinal cell types, such as photoreceptor cells, which are the therapeutic target for most inherited retinal disorders, providing a versatile platform for selective retinal cell type cargo delivery.

## CONCLUSIONS

This work demonstrates that dual-enzyme PLGA NMs can be engineered to actively remodel the vitreoretinal interface and enhance intravitreal access to the neural retina. By integrating urease-driven propulsion with collagenase-mediated matrix remodeling, Col/Ur NMs overcome a major limitation of previous enzymatic and nanoparticle-based approaches which lack of spatially controlled transport across the ILM. The combined enzymatic activity was required for efficient movement through vitreous models, *ex vivo* ILM crossing, and retinal entry, whereas propulsion or collagenase presentation alone was insufficient. Importantly, the barrier-modulating effect translated *in vivo*. Fuel-activated Col/Ur NMs crossed the laminin-positive ILM and produced localized remodeling of the vitreoretinal interface, without causing major acute retinal toxicity or measurable long-term photoreceptor degeneration under the tested conditions. This indicates that the platform can generate permissive paths across the ILM while preserving retinal architecture, supporting its potential as a controlled and biodegradable approach for ocular barrier modulation.

The functional relevance of this strategy was shown by combining Col/Ur NMs with GFP mRNA-loaded LNPs. LNPs alone produced detectable retinal GFP expression, whereas co-administration with fuel-activated Col/Ur NMs redirected the expression profile toward the inner retina/GCL. This result positions the NMs not as replacement gene carriers, but as active adjuvants that can reshape the biodistribution and transfection pattern of co-administered LNPs.

Overall, these findings expand the role of NMs in biomedicine from active transport vehicles to programmable modulators of biological barriers. By enabling localized remodeling of the vitreoretinal interface and redirecting intravitreal LNP-mediated expression toward the GCL, this platform opens a path toward combination mRNA therapies for diseases affecting retinal ganglion cells and the optic nerve, including glaucoma. Future work should focus on evaluating therapeutic mRNA cargos in disease-relevant models.

## MATERIALS AND METHODS

### PLGA NP synthesis

PLGA NPs were synthesized by an oil-in-water emulsion (OW) method. The protocol was adapted from Fraire et al.^[26]^ Briefly, 10 mL of an aqueous solution of 100 mg Mowiol of 31 kDa (Thermo) was sonicated for 20 minutes and stirred for 10 more minutes, until obtaining complete dissolution. Then, 30 mg of PLGA of 24-38 kDa and composition 50:50 (BLDpharm) was dissolved in 9 mL of Ethyl Acetate anhydrous 99.8% (Sigma). The oil-in-water emulsion was precisely controlled by adding the PLGA solution (organic phase) into the Mowiol solution (aqueous phase) using a 21G needle, a flow rate of 5 mL/min and while stirring at 200 rpm. After the addition, the sample was homogenized using a 3 mm tip sonicator (Branson) for 1 minute at 55% intensity. Finally, the organic solvent was evaporated by letting the sample stirring (200 rpm) in an open flask overnight (21 hours). Labeled PLGA NPs were obtained by adding 20 µL of Cyanine5 NHS (Lumiprobe) after the tip sonication step (stock: 5 mg/mL in 25% DMSO, 75% MQ-water). The synthesized PLGA NPs were coated with 25 kDa branched PEI (Sigma-Aldrich). For this, 50 µL of PEI (0.1% v/v) were added to 0.5mL of 1 mg/mL PLGA NPs and incubated for 30 min under shaking. PEI-coated PLGA NPs were washed by centrifugation at 3500 rcf for 15 min at 4 °C.

Urease from Canavalia ensiformis Type IX (50,000–100,000 units g−1 solid) and collagenase Type I from Clostridium histolyticum were purchased from Sigma-Aldrich and used to functionalize NMs and NPs. Briefly, the pellet of PEI-coated PLGA NPs was resuspended in 480 µL of Milli-Q water, followed by the addition of 20 µL of grade II glutaraldehyde (Glu; Sigma-Aldrich) diluted 1:10 from the stock solution in Milli-Q water. The mixture was shaken for 2 h to activate the amine groups of the PEI layer. Glu-activated PLGA NPs were collected by centrifugation at 3,500 × g for 15 min. For each formulation, the pellet was resuspended in 500 µL of PBS containing both collagenase (5 mg/mL) and urease (3 mg/mL) for Col/Ur NMs, urease alone (3 mg/mL) for Ur NMs, or collagenase alone (5 mg/mL) for Col NPs. The designation Col NPs reflects the absence of enhanced diffusion in particles functionalized with collagenase alone. All formulations were incubated for 24 h with end-over-end mixing on a rotary shaker. The functionalized particles were then collected by centrifugation at 3,500 × g for 15 min and resuspended in 50 µL of PBS for further experiments. For Col/Ur NMs, the number of particle-associated molecules per particle was estimated separately for collagenase and urease by two-color dSTORM, as described below.

For the physicochemical characterization, NMs/NPs were washed and resuspended in MQ water, after which they were transferred either into a disposable folded capillary cell (Malvern, Worcestershire, UK) or into a disposable cuvette (Brand, Wertheim, Germany) for further measurement of their ζ potential or hydrodynamic size, respectively, using a Malvern Zetasizer Nano® (Malvern Instruments Ltd, Worcestershire, UK). The measurements were performed in triplicate at a temperature of 25 °C.

### Enzymatic activity

The enzymatic activity of collagenase was determined by the EnzChekTM Gelatinase/Collagenase Assay (Invitrogen™) and urease activity was determined by the Urease Activity Assay Kit (Sigma-Aldrich), both according to the manufacturer’s protocol.

### dSTORM

Visualization of surface urease and collagenase (dSTORM). Urease and collagenase were labeled with maleimide-C5-Alexa Fluor 488 and maleimide-Cyanine5, respectively. Each enzyme was incubated with the appropriate dye in an enzyme:dye 1:10 molar ratio in darkness overnight. The unattached dyes were removed with a PD-10 column Sephadex™ G-25 M and by dialysis (10,000 MWCO). PLGA NPs were functionalized as previously described including 20% of labeled enzymes. For STORM visualization, samples were deposited for 15 min in a custom-made chamber before exchanging the solution for GLOX buffer (oxygen-scavenging system: glucose oxidase at 0.5 mg/mL and catalase at 35 µg/mL, glucose 5% w/v and β-mercaptoethylamine 100 mM). A Nikon N-dSTORM system with total internal reflection fluorescence (TIRF) was used for imaging the samples. The acquisition was performed for 10,000 frames exciting with 647 nm laser (160 mW) and 10,000 frames exciting with 488 nm laser (80 mW), at 10 ms exposure time. Single-molecule localizations were processed with the NIS element Nikon software and dSTORM images were further filtered by density (background removal). Using the same software, 200 clusters were analyzed for the quantitative analysis of free enzymes localizations and 25 NPs for the attached quantification. The surface enzyme quantification was precisely corrected using the ratio localization/enzyme previously measured (Figure S1) and the percentage of fluorescent enzyme used during functionalization (20%).

### Single particle motion and in vitro swarming analysis

For observation and video recording, 5 µL of NPs/NMs (0.001 mg/mL) were placed at the center of a Secure-Seal spacer (9 mm diameter, 0.12 mm depth; Thermo Fisher Scientific) attached to a glass slide and mixed thoroughly with PBS containing either 0 mM or 300 mM urea. 30-second videos were recorded at 50 fps using an inverted Leica Thunder microscope coupled to a K8 Scientific CMOS camera, with a 100x oil-immersion objective in bright-field mode.

The videos were post-processed using a custom-made python script to remove the background and extract the trajectories of individual NPs/NMs. Background removal was achieved by subtracting the average image computed from 100 randomly selected frames from each frame (Eq. 1).

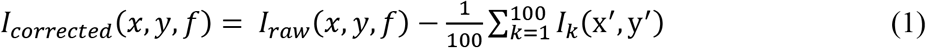

where *I*_*raw*_(*x*, *y*, *f*) is the intensity at pixel (*x*, *y*) in frame *f* of the video, *I*_*k*_(*x*′, *y*′) is the intensity at pixel (*x* ′, *y*′) in the *k*-*th* selected frame, and *I*_*corrected*_(*x*, *y*, *f*) is the resulting frame.

The individual NPs/NMs were then tracked by applying the trackpy algorithm^[28]^ to obtain their trajectories. The mean squared displacement (MSD) was calculated according to the following equation (Eq. 2):

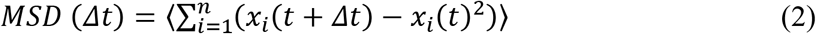

where *t* is the time in seconds and n = 2, as the analysis was performed on two-dimensional videos. Finally, the diffusion coefficient D [µm²/s¹] was extracted by fitting the MSD to Eq. 3:

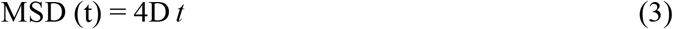

The optical videos of NM swarms were acquired as previously described,^[29]^ using a 2.5× objective. For this, a 2 µL droplet of NMs suspended in PBS was placed in the central plane of a 35 mm glass-bottom µ-Dish containing 3 mL of either PBS or 300 mM urea in PBS. After adding the droplet, 2 min videos were recorded at 25 frames per second. To calculate the cumulative area covered by the NM swarms, the background was first subtracted from each frame using a snapshot acquired before NM addition. An intensity threshold corresponding to 10% of the global maximum intensity was then applied to all samples. Pixels with intensity values above this threshold were considered as area occupied by the NM swarm. Using this threshold, the pixel intensity *I* of pixel number *n* in frame number *i* of the video is converted into a binary image using (Eq 4):

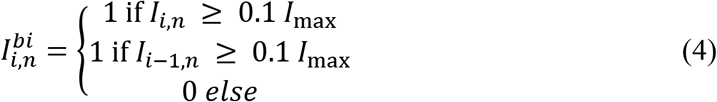

where *I*_max_ is the global maximum intensity of a pixel in the video. The area is then calculated as the sum of the binary pixel intensities (Eq. 4):

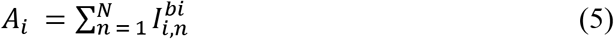

with *N* being the total number of pixels.

For diffusion studies in full bovine vitreous, Col/Ur NMs were injected in PBS in the absence or presence of 300 mM urea, while Ur NMs and Col NPs were injected in PBS containing 300 mM urea. All samples were administered using a 30G needle at a total injection volume of 10 µL and a nanomaterial concentration of 0.9 mg/mL, corresponding to 9 µg of nanomaterial per injection. To allow fluorescence tracking, the nanomaterials were synthesized using Cy5-loaded PLGA cores. Their diffusion within the vitreous matrix under the different experimental conditions was followed by fluorescence imaging over a 30 min time lapse, and the cumulative diffused area was calculated as described above.

### Rheological characterization of collagen degradation

Rheological measurements were performed using an MCR 702 rheometer from Anton Paar, equipped with a 40 mm diameter cone plate (CP40-1, no. 2627). This cone had a fixed working gap of 0.078 mm. Collagen aliquots (1 mL) were incubated at 37 °C under three conditions: alone (control), in the presence of Col/Ur NMs (0.9 mg/mL), and with free collagenase (5 mg/mL). A 350 µL portion of each sample was transferred to the rheometer’s Peltier system, in triplicate, and flow viscosity curves were recorded using a logarithmic ramp of shear rates from 1 to 100 s⁻¹. The Peltier was constantly maintained at 37 °C.

### Dissection & culture of vitreoretinal explants

Bovine vitreoretinal explants were prepared as previously described.^[42]^ In short, fresh bovine eyes were obtained from a local slaughterhouse and transported in cold CO_2_ independent medium (Gibco®, Paisley, UK). The extra-ocular tissue was removed, disinfected with 20% ethanol and the eyes were warmed for 10 - 15 minutes at 37°C before dissection. Next, the sclera was punctured with a 21G needle 10 mm below the limbus. After removal of the anterior segment, the retina is gently detached from the choroid at the rim of the eyecup using fine tweezers and brushes, except at the side of the optic nerve. The vitreous is gently pulled down with the attached retina. After cutting the optic nerve, the whole tissue is slid with the vitreous upwards into a culture dish of 10 cm filled with cold CO_2_ independent medium. Finally, vitreoretinal explants were cut with a scalpel (up to 1.5 cm^2^). A plastic Pasteur pipette with a cut tip is used to gently transfer the vitreoretinal explant to a home-made filter insert (based on TRAKETCH® PC 0.4 cc R300, SABEU GmbH & Co.) in a 10 cm dish (Corning®). After removal of excess amounts of vitreous, nanomaterials were horizontally injected in the vitreous. Finally, 20 ml of supplemented Neurobasal^®^-A medium (2% B27® supplement, 2% Penicillin-streptomycin and 1% glutamine) is added below the explant filter, and the vitreoretinal explant is placed in an incubator with 5% CO_2_ at 37 °C for 24h.

### Ex vivo intravitreal injection of nanomaterials

For intravitreal injection in vitreoretinal explants, nanomaterials were horizontally injected into the vitreous layer using a 30G needle. A total volume of 100 µL was administered through multiple injections from different directions toward the center of the explant. NMs were injected at concentrations of 0.5 or 0.9 mg/mL, corresponding to total administered doses of 50 or 90 µg per explant, respectively, in the absence or presence of 300 mM urea.

### Fixation, cryopreservation, sectioning and immunostaining

Following treatment, vitreoretinal explants were fixed with 4% paraformaldehyde (PFA) for 2h at 4°C. Subsequently, the following cryopreservation protocol was used: 30% sucrose overnight at 4°C, 30%sucrose/O.C.T (1:1) for 3h at 4°C, pure OCT for 3h at room temperature. Next, the explants were transferred to cryomolds containing fresh OCT, snap frozen in isopentane cooled with dry ice and stored at -20°C until sectioning. Retinal cryosections with a thickness of 12 μm were prepared using the Leica Cryostat (CM 1950) and mounted on SuperFrost® Plus slides (Thermo Scientific). For immunostaining of the ILM, a washing step was performed for 10 minutes in PBS to remove the OCT. The sections were permeabilized for 5 minutes with 0.1% Triton X-100, then washed with PBS. Subsequently, they were blocked for 1 hour at room temperature in 5% goat serum, followed by overnight incubation at 4 °C with a primary collagen IV antibody (ab6586, Abcam) diluted 1:200 in 5% goat serum. Afterwards, the sections were washed for 10 minutes in PBS and incubated for 1h at room temperature with a 1:500 dilution of a secondary 488 Alexa Fluor antibody (Invitrogen) and Hoechst (Invitrogen) in 5% goat serum. Following a final washing step in PBS, the slides were mounted with 1:1 PBS/glycerol. Imaging was performed by using the Nikon A1R. Only bovine vitreoretinal cryosections with detectable Cy5 fluorescence were included in the compartment-distribution analysis. Within each section, Cy5 fluorescence was quantified in three regions of interest (vitreous, ILM/interface, and retina). The signal in each region was expressed as a percentage of the summed Cy5 signal across all three regions in that section.

### Synthesis of lipid NPs

LNPs were prepared via microfluidic mixing with the NanoAssembler^TM^ Spark^TM^ device. Briefly, the ethanol phase contained the ionizable lipid C12-200 (Corden Pharma, Liestal, Switzerland), helper lipid DSPC (1,2-distearoyl-sn-glycero-3-phosphocholine), cholesterol and DMG-PEG2000 (1,2-dimyristoyl-rac-glycero-3-methoxypolyethylene glycol-2000) (Avanti Polar Lipids) in a molar ratio of 50:10:38.5:1.5. The aqueous phase consisted of GFP (CleanCap® GFP mRNA, TriLink, San Diego, CA) encoding mRNA dissolved in 25 mM sodium acetate buffer (pH 4). LNPs were synthesized at a nitrogen-to-phosphate ratio (N/P) of 6. After synthesis, LNPs were dialyzed against PBS buffer in a 12,000 MWCO dialysis unit (Pure-A-Lyzer^TM^ Mini or Maxi dialysis kit) for 2h at 4°C to discard residual ethanol. LNP batches were stored at 4°C until use. The physicochemical properties of the LNPs were characterized by dynamic light scattering (DLS). To this end, the hydrodynamic size, polydispersity index (PDI) and zeta potential were measured in HEPES buffer (20 mM, pH 7.4) using a Malvern Zetasizer nano-ZS (Malvern Instruments, Worcestershire, U.K.). The mRNA concentration and encapsulation efficiency were determined by use of the Quant-iT™ RiboGreen® RNA assay (Thermo Fisher, Waltham, MA, USA).

### Ethics statement and animal handling

WT/WT mice (C57BL/6J) were bred and housed in the animal research facilities at the University of Barcelona. Animals were provided with food and water ad libitum and maintained in a temperature-controlled environment in a 12/12 h light–dark cycle. All procedures were performed according to the ARVO statement for the Use of Animals in Ophthalmic and Vision Research, as well as to the regulations of the Animal Care facilities at the University of Barcelona. All animal procedures were evaluated and approved by the Animal Research Ethics Committee (CEEA) of the University of Barcelona and the Ethical Committee for Animal Experimentation (AEC) of the Generalitat de Catalunya (protocols C-449/18 and C-15/22), according to the European Directive 2010/63/EU and other relevant national guidelines. Equivalent proportions of male and female mice were used for the experiments.

### In vivo mouse intravitreal injections

P30-P60 WT/WT adult mice were subjected to intravitreal injections as described previously.^[43]^ For the *in vivo* experiments, each independently injected and processed eye was considered an eye-level biological replicate and the experimental unit for retinal imaging and fluorescence quantification. Data were obtained from six eyes from three mice per experimental group, unless otherwise indicated. To account for the smaller murine vitreous cavity, the injection volume was reduced from 100 µL in bovine vitreoretinal explants to 1 µL per mouse eye *in vivo*. Col/Ur NMs were administered at 1 mg/mL (1 µg per eye), close to the highest concentration tested *ex vivo* (0.9 mg/mL). This maintained a comparable nanomotor concentration in the injectate while reducing the total mass administered per eye. For all urea-containing groups, the injectate contained 300 mM urea, corresponding to 0.30 µmol per mouse eye. The local urea concentration at the vitreoretinal interface after injection was not measured. Because only one urea dose was tested *in vivo*, the minimum dose required to alter retinal delivery and the relationship between urea dose and ILM remodeling remain undetermined. Two to three animals, corresponding to four to six eyes, were treated with either 1 µL of PBS, 300 mM urea in PBS, 1 mg/mL Cy5-labeled Col/Ur NMs in the presence of 300 mM urea in PBS, 1 mg/mL GFP mRNA-loaded LNPs in PBS, 1 mg/mL GFP mRNA-loaded LNPs in the presence of 300 mM urea in PBS, 1 mg/mL GFP mRNA-loaded LNPs combined with 1 mg/mL Cy5-labeled Col/Ur NMs in PBS, or 1 mg/mL GFP mRNA-loaded LNPs combined with 1 mg/mL Cy5-labeled Col/Ur NMs in the presence of 300 mM urea in PBS . Injected retinas were collected and processed at 2 days or 30 days post-treatment for immunohistochemistry. The experimental groups were predefined, and each independently injected and processed eye was considered an eye-level biological replicate and the experimental unit. Two to three mice, corresponding to four to six eyes, were included per experimental group; GFP fluorescence analyses included six eyes from three mice per group. The animal experiments are reported in accordance with the ARRIVE 2.0 guidelines.

### Tissue dissection and sample preparation

Mouse retinas were dissected, fixed and cryoprotected for immunofluorescence detection as previously described.^[44]^

### Immunohistochemistry

For immunohistochemistry, 10 μm retinal sections were recovered on commercial Superfrost Plus glass slides (Electron Microscopy Sciences, Hatfield, PA), treated and immunodetected as previously described.^[45]^ Briefly, retinal sections were washed with PBS, permeabilized for 20 minutes at RT (0.5% Triton X-100 in PBS), washed with PBST, blocked for 1 hour at RT with blocking solution (5% Normal Goat Serum in PBS). Primary antibodies were incubated overnight at 4°C with blocking solution. The primary antibodies and corresponding dilutions were as follows: mouse anti-Rhodopsin (clone 1D4, 1:250, ab5414, Abcam, Cambridge, UK), Rabbit anti-Red/Green (L/M) Opsin (1:300, AB5405, Merck, Burlington, MA), rabbit anti-Laminin (1:100, L9393, Sigma-Aldrich, Burlington, MA), mouse anti-GFAP (1:300, MAB360, Sigma-Aldrich, Burlington, MA), rabbit anti-IBA1 (1:500, ab178846, Abcam, Cambridge, UK), mouse anti-GFP (1:100, ab1218, Abcam, Cambridge, UK). After incubation, slides were washed with PBST and incubated with secondary antibodies conjugated to Alexa Fluor 488 anti-mouse (1:300, A11017), Alexa Fluor 568 anti-rabbit (1:300, A11011), Lectin PNA conjugated to Alexa Fluor 647 (1:50, L32460) (all from Life Technologies, Carlsbad, CA) and DAPI fluorescent dye (1:1000, Roche Diagnostics, Indianapolis, IN) for 1 hour at RT in blocking solution. After secondary antibody incubation slides were washed again in PBST and mounted in ProLong® Gold (Invitrogen, Carlsbad, CA) and analyzed by confocal microscopy (LSM880, Zeiss, Jena, Germany). Fiji software^[46]^ was used for measuring the ONL thickness. Fluorescence intensities were measured using the integrated density parameter in three ROIs (Regions of interest) covering the same area, and then applying the corrected total cell fluorescence formula (CTCF = Integrated density of desired region – (Area of desired region x Mean fluorescence of 3 background readings)). TUNEL cell death assay was performed in 10 μm retinal sections using the In Situ Cell Death Detection Kit (11684795910, Roche Diagnostics, Indianapolis, IN), following the manufacturer’s protocol.

### Statistical analysis

All graphs and statistical analyses were performed using Prism 10.1.1 (GraphPad Software). Data are presented as mean ± SD unless otherwise stated; motion analyses are presented as mean ± SEM when indicated in the figure legends, and individual data points are shown where applicable. Sample sizes (N) are indicated in each figure legend. Normality and homogeneity of variance were assessed, when sample size allowed, using the D’Agostino–Pearson normality test and Bartlett’s test, respectively. For normally distributed datasets, comparisons between two groups were performed using a two-tailed unpaired Student’s t-test; comparisons among three or more groups were performed using one-way ANOVA followed by Tukey’s multiple-comparisons test; and analyses involving more than one independent variable, including compartment- or layer-resolved comparisons, were performed using two-way ANOVA followed by multiple-comparisons testing. For non-normally distributed datasets, or when the assumptions for parametric testing were not met, pairwise comparisons were performed using the Mann–Whitney U test. Accordingly, t-tests were used for two-condition enzymatic activity and diffusion-coefficient comparisons, one-way ANOVA was used for rheological comparisons among collagen-degradation conditions, two-way ANOVA with multiple comparisons was used for compartment-resolved nanomotor localization in vitreoretinal explants, and Mann–Whitney U tests were used for *in vivo* GFP fluorescence quantification. P values <0.05 were considered statistically significant and are indicated as ns, not significant; *P < 0.05, **P < 0.01, ***P < 0.001 and ****P < 0.0001.

## ACKNOWLEDGMENTS

This research was funded by HR21-00208 (Fundación “La Caixa”) awarded to S.S. and grant PID2022-140957OB-I00 (MCIN/AEI/10.13039/501100011033/“ERDF A way of making Europe”) awarded to G.M. J.C.F. gratefully acknowledges the financial support from the Spanish Ministry of Science through the Ramón y Cajal Grant No. RYC2023-043053-I. J.C.F. (2021BP-00079) and A.G.C. (2023DI-00122) acknowledge AGAUR (Generalitat de Catalunya) for their support. D.E.U. acknowledge Fundación Científica Asociación Española contra el Cáncer (AECC) for Grant Support No. POSTD258025ESPO. The Research Foundation Flanders is acknowledged for project funding (K.P.: 1226224N).

## AUTHOR CONTRIBUTIONS

J.C.F. led the study, and conceived the initial idea together with S.S. and K.R. D.E.U. performed the rheological characterization of collagen degradation. K.P. and K.R. led the *ex vivo* experiments in vitreoretinal explants. K.D.C. performed the enzymatic characterization of the NMs and carried out all *ex vivo* vitreoretinal explant experiments under the supervision of K.P. and K.R. J.C.F., A.G.C. and C.P.M. performed the synthesis and characterization of the core particles, the nanomotor functionalization, and the in vitro characterization of self-propulsion and swarming. F.L. developed and implemented the codes for the analysis of motion parameters, including diffusion coefficient, mean squared displacement and swarming covered area, and contributed to the analysis of inner limiting membrane crossing in vitreoretinal explants. C.P.M. performed the dSTORM characterization of the NMs under the supervision of S.P. W.L. synthesized the lipid NPs used for the *in vivo* combination experiments. G.M. and V.T. led the *in vivo* experiments, and V.T. and A.F.T. performed all *in vivo* experiments. S.S., K.R. and G.M. acquired funding. J.C.F. and S.S. provided overall guidance. All authors discussed the results and contributed to the revision of the manuscript.

## ADDITIONAL INFORMATION

OpenAI ChatGPT was used during manuscript preparation to assist with language editing and sentence restructuring. All scientific content, interpretations, references and final wording were reviewed and verified by the authors, who take full responsibility for the submitted work.

## DATA AVAILABILITY

The data that support the findings of this study are available from the corresponding author upon reasonable request.

## TOC

Biodegradable dual-enzyme PLGA nanomotors combine urease-driven transport with collagenase-mediated remodeling of the vitreoretinal interface. After intravitreal administration, the nanomotors create localized openings in the inner limiting membrane and alter the retinal distribution of co-administered mRNA lipid nanoparticles, enriching reporter expression toward inner retinal layers without detectable long-term photoreceptor degeneration under the tested conditions.

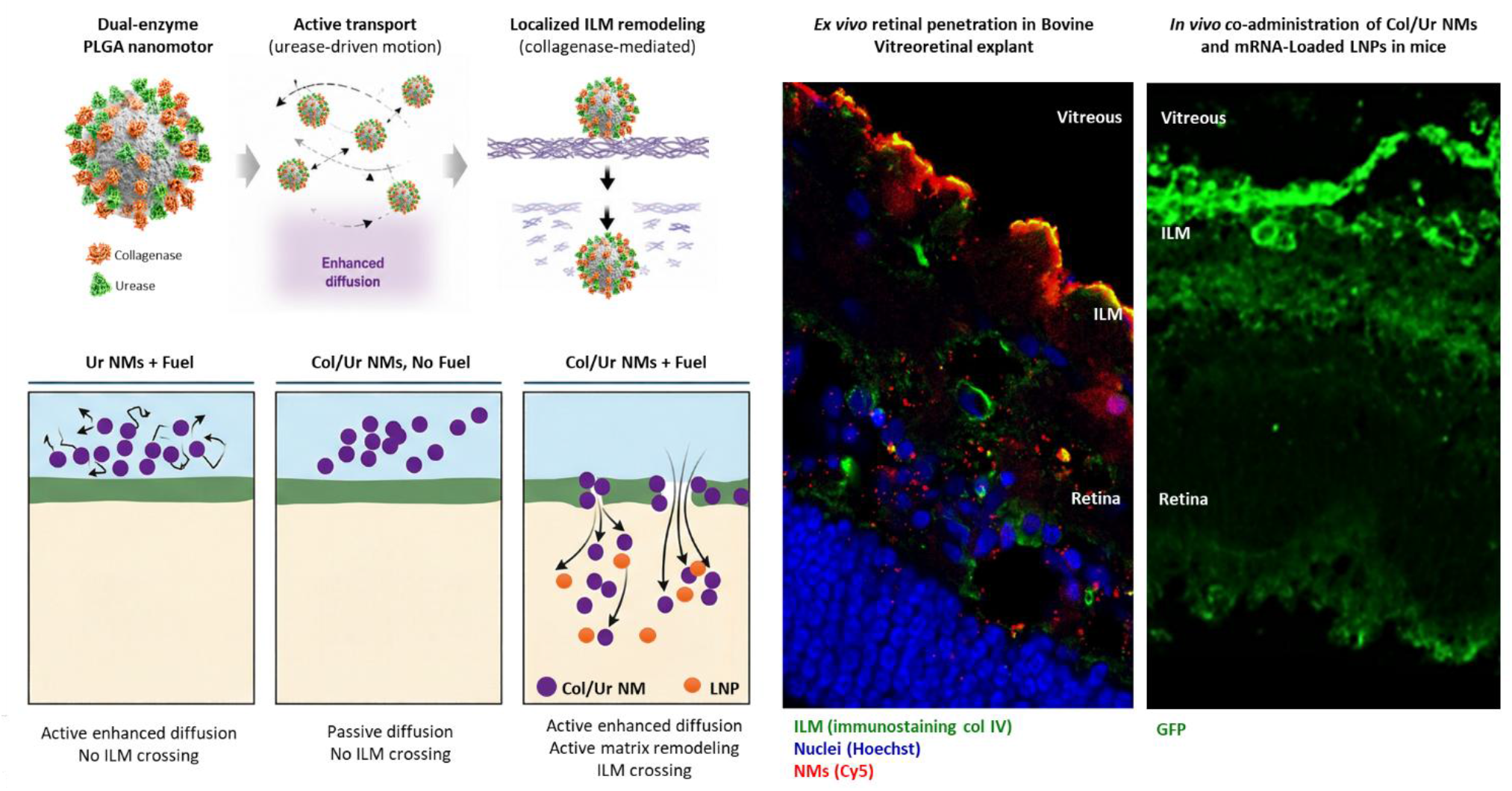

## REFERENCES

[1] K. Peynshaert, J. Devoldere, S. C. De Smedt, K. Remaut, Adv. Drug Deliv. Rev. 2018, 126, 44.

[2] J. Devoldere, K. Peynshaert, H. Dewitte, C. Vanhove, L. De Groef, L. Moons, S. Y. Özcan, D. Dalkara, S. C. De Smedt, K. Remaut, Journal of Controlled Release 2019, 307, 315.

[3] Y. Liu, J. D. Eastwood, D. E. Alba, S. Velmurugan, N. Sun, V. Porciatti, R. K. Lee, W. W. Hauswirth, J. Guy, H. Yu, Gene Ther. 2022, 29, 368.

[4] E. Sarzi, M. Seveno, C. Piro-Mégy, L. Elzière, M. Quilès, M. Péquignot, A. Müller, C. P. Hamel, G. Lenaers, C. Delettre, Sci. Rep. 2018, 8, DOI 10.1038/s41598-018-20838-8.

[5] L. M. Riedmayr, K. S. Hinrichsmeyer, S. B. Thalhammer, D. M. Mittas, N. Karguth, D. Y. Otify, S. Böhm, V. J. Weber, M. D. Bartoschek, V. Splith, M. Brümmer, R. Ferreira, N. Boon, G. M. Wögenstein, C. Grimm, J. Wijnholds, V. Mehlfeld, S. Michalakis, S. Fenske, M. Biel, E. Becirovic, Nat. Commun. 2023, 14, DOI 10.1038/s41467-023-42386-0.

[6] S. Tavakoli, K. Peynshaert, T. Lajunen, J. Devoldere, E. M. del Amo, M. Ruponen, S. C. De Smedt, K. Remaut, A. Urtti, Journal of Controlled Release 2020, 328, 952.

[7] T. Wang, T. Yu, Q. Liu, T. C. Sung, A. Higuchi, Mol. Ther. Nucleic Acids 2024, 35, DOI 10.1016/j.omtn.2024.102236.

[8] K. Peynshaert, J. Devoldere, A. K. Minnaert, S. C. De Smedt, K. Remaut, Curr. Eye Res. 2019, 44, 465.

[9] K. Peynshaert, J. Devoldere, V. Forster, S. Picaud, C. Vanhove, S. C. De Smedt, K. Remaut, Drug Deliv. 2017, 24, 1384.

[10] W. Li, H. Vanluchene, L. Raes, K. Peynshaert, L. Veys, S. G. Hernández, E. De Lombaerde, B. G. De Geest, N. N. Sanders, L. Moons, K. Raemdonck, L. De Groef, K. Remaut, Journal of Controlled Release 2025, 385, DOI 10.1016/j.jconrel.2025.114027.

[11] K. De Clerck, E. De Coster, L. Paoletti, S. De Smedt, K. Remaut, K. Peynshaert, Drug Deliv. Transl. Res. 2026, 16, 1860.

[12] D. Huang, Y. S. Chen, Q. Xu, J. Hanes, I. D. Rupenthal, European Journal of Pharmaceutical Sciences 2018, 118, 124.

[13] X. Ju, C. Chen, C. M. Oral, S. Sevim, R. Golestanian, M. Sun, N. Bouzari, X. Lin, M. Urso, J. S. Nam, Y. Cho, X. Peng, F. C. Landers, S. Yang, A. Adibi, N. Taz, R. Wittkowski, D. Ahmed, W. Wang, V. Magdanz, M. Medina-Sánchez, M. Guix, N. Bari, B. Behkam, R. Kapral, Y. Huang, J. Tang, B. Wang, K. Morozov, A. Leshansky, S. A. Abbasi, H. Choi, S. Ghosh, B. Borges Fernandes, G. Battaglia, P. Fischer, A. Ghosh, B. Jurado Sánchez, A. Escarpa, Q. Martinet, J. Palacci, E. Lauga, J. Moran, M. A. Ramos-Docampo, B. Städler, R. S. Herrera Restrepo, G. Yossifon, J. D. Nicholas, J. Ignés-Mullol, J. Puigmartí-Luis, Y. Liu, L. D. Zarzar, C. W. Shields, L. Li, S. Li, X. Ma, D. H. Gracias, O. Velev, S. Sánchez, M. J. Esplandiu, J. Simmchen, A. Lobosco, S. Misra, Z. Wu, J. Li, A. Kuhn, A. Nourhani, T. Maric, Z. Xiong, A. Aghakhani, Y. Mei, Y. Tu, F. Peng, E. Diller, M. S. Sakar, A. Sen, J. Law, Y. Sun, A. Pena-Francesch, K. Villa, H. Li, D. E. Fan, K. Liang, T. J. Huang, X. Z. Chen, S. Tang, X. Zhang, J. Cui, H. Wang, W. Gao, V. Kumar Bandari, O. G. Schmidt, X. Wu, J. Guan, M. Sitti, B. J. Nelson, S. Pané, L. Zhang, H. Shahsavan, Q. He, I. D. Kim, J. Wang, M. Pumera, ACS Nano 2025, 19, 24174.

[14] S. Chen, D. E. Fan, P. Fischer, A. Ghosh, K. Göpfrich, R. Golestanian, H. Hess, X. Ma, B. J. Nelson, T. Patiño Padial, J. Tang, K. Villa, W. Wang, L. Zhang, A. Sen, S. Sánchez, Nat. Nanotechnol. 2025, 20, 990.

[15] N. Ruiz-González, D. Esporrín-Ubieto, A. C. Hortelao, J. C. Fraire, A. C. Bakenecker, M. Guri-Canals, R. Cugat, J. M. Carrillo, M. Garcia-Batlletbó, P. Laiz, T. Patiño, S. Sánchez, Small 2024, DOI 10.1002/smll.202309387.

[16] M. Serra-Casablancas, V. Di Carlo, D. Esporrín-Ubieto, C. Prado-Morales, A. C. Bakenecker, S. Sánchez, ACS Nano 2024, 18, 16701.

[17] D. Esporrín-Ubieto, N. Ruiz-González, V. Di Carlo, D. Sánchez-deAlcázar, F. Lezcano, A. Pushkareva Fazullina, S. Sánchez, Adv. Funct. Mater. 2026, 36, DOI 10.1002/adfm.202510203.

[18] Z. Wu, J. Troll, H. H. Jeong, Q. Wei, M. Stang, F. Ziemssen, Z. Wang, M. Dong, S. Schnichels, T. Qiu, P. Fischer, Sci. Adv. 2018, 4, 1.

[19] J. Yu, D. Jin, K. F. Chan, Q. Wang, K. Yuan, L. Zhang, Nat. Commun. 2019, 10, 1.

[20] E. Yildiz, U. Bozuyuk, E. Yildiz, F. Wang, M. Han, A. C. Karacakol, D. Sheehan, Y. Yu, M. Sitti, Advanced Science 2025, 12, DOI 10.1002/advs.202507569.

[21] B. Chen, M. Ding, H. Tan, S. Wang, L. Liu, F. Wang, H. Tian, J. Gao, Y. Ye, D. Fu, J. Jiang, J. Ou, D. A. Wilson, Y. Tu, F. Peng, Appl. Mater. Today 2022, 27, DOI 10.1016/j.apmt.2022.101455.

[22] X. Ju, K. Palacká, R. Velluvakandy, J. Michalička, M. Pumera, J. Am. Chem. Soc. 2025, 147, 45405.

[23] L. Motyčková, F. Peter, L. Geisweid, N. Junker, M. I. R. de Asúa Pérez-Serrano, M. Tabarova, R. Curticean, I. Wacker, R. R. Schröder, M. Hammer, D. Missirlis, M. Alarcón-Correa, P. Fischer, 2026, DOI 10.64898/2026.01.12.699029.

[24] A.-K. Minnaert, V.-P. Nguyen, A. Harizaj, I. Goemaere, B. Van Puyvelde, M. Dhaenens, F. Sauvage, D. Deforce, S. Salmaso, P. Caliceti, K. Braeckmans, K. Peynshaert, Y. M. Paulus, S. C. De Smedt, K. Remaut, Journal of Controlled Release 2025, 383, 113753.

[25] Q. Chen, S. Liu, P. Qin, J. Xue, P. Deng, Z. Li, J. Whitelock, T. Guo, K. Liang, J. Mater. Chem. B 2025, 13, 8897.

[26] J. C. Fraire, C. Prado-Morales, A. Aldaz Sagredo, A. G. Caelles, F. Lezcano, X. Peetroons, A. C. Bakenecker, V. Di Carlo, S. Sánchez, ACS Appl. Mater. Interfaces 2024, 16, 47192.

[27] L. Shi, S. Ramsay, R. Ermis, D. Carson, Journal of Wound, Ostomy & Continence Nursing 2011, 38, 514.

[28] D. B. Allan; T. Caswell; N. C. Keim; C. M. van der Weland; R. W. Verweij, 2025, DOI 10.5281/zenodo.16089574.

[29] J. C. Fraire, M. Guix, A. C. Hortelao, N. Ruiz-González, A. C. Bakenecker, P. Ramezani, C. Hinnekens, F. Sauvage, S. C. De Smedt, K. Braeckmans, S. Sánchez, ACS Nano 2023, 17, 7180.

[30] T. Patiño Padial, S. Chen, A. C. Hortelão, A. Sen, S. Sánchez, Nat. Rev. Mater. 2025, DOI 10.1038/s41578-025-00818-x.

[31] D. Chan, G. J. Won, A. T. Read, C. R. Ethier, E. Thackaberry, S. R. Crowell, H. Booler, V. Bantseev, J. M. Sivak, J. R. Soc. Interface 2022, 19, DOI 10.1098/rsif.2021.0734.

[32] J. Puranen, V. P. Ranta, M. Ruponen, A. Urtti, A. Sadeghi, Exp. Eye Res. 2023, 235, DOI 10.1016/j.exer.2023.109638.

[33] S. Naguib, A. Bernardo-Colón, T. S. Rex, Exp. Eye Res. 2021, 202, DOI 10.1016/j.exer.2020.108369.

[34] H. J. Kaplan, C.-W. Chiang, S.-K. Song, Invest. Ophthalmol. Vis. Sci. 2010, 51, 4414.

[35] S. Goddaer, E. De Coster, E. Callens, E. Van Caenegem, O. Van den Heule, R. W. J. Collin, K. Peynshaert, F. Van Nieuwerburgh, K. Braeckmans, K. Remaut, Drug Deliv. Transl. Res. 2026, DOI 10.1007/s13346-025-02036-y.

[36] S. Chen, Z. Deng, D. Ji, Biomedicine and Pharmacotherapy 2024, 178, DOI 10.1016/j.biopha.2024.117108.

[37] N. Ruiz-González, D. Esporrín-Ubieto, I. D. Kim, J. Wang, S. Sánchez, ACS Nano 2025, 19, 8411.

[38] A. Krishnan, D. G. Callanan, V. G. Sendra, A. Lad, S. Christian, R. Earla, A. Khanehzar, A. J. Tolentino, V. A. S. Vailoces, M. K. Greene, C. J. Scott, D. Y. Kunimoto, T. S. Hassan, M. A. Genead, M. J. Tolentino, Pharmaceuticals 2024, 17, 481.

[39] A. Krishnan, V. G. Sendra, D. Patel, A. Lad, M. K. Greene, P. Smyth, S. A. Gallaher, Ú. M. Herron, C. J. Scott, M. Genead, M. Tolentino, Front. Immunol. 2023, 14, DOI 10.3389/fimmu.2023.1237016.

[40] A. Matsumoto, K. Yonehara, Current Biology 2026, 36, R41.

[41] J. Henderson, J. O’Callaghan, M. Campbell, Vision Res. 2024, 225, DOI 10.1016/j.visres.2024.108502.

[42] K. Peynshaert, J. Devoldere, V. Forster, S. Picaud, C. Vanhove, S. C. De Smedt, K. Remaut, 10.1080/10717544.2017.1375578 2017, 24, 1384.

[43] A. Garanto, 2022, pp. 321–332.

[44] V. Toulis, A. Garanto, G. Marfany, 2016, pp. 85–101.

[45] V. Toulis, S. García-Monclús, C. de la Peña-Ramírez, R. Arenas-Galnares, J. F. Abril, S. V. Todi, N. Khan, A. Garanto, M. do C. Costa, G. Marfany, Cell Rep. 2020, 33, DOI 10.1016/j.celrep.2020.108360.

[46] J. Schindelin, I. Arganda-Carreras, E. Frise, V. Kaynig, M. Longair, T. Pietzsch, S. Preibisch, C. Rueden, S. Saalfeld, B. Schmid, J. Y. Tinevez, D. J. White, V. Hartenstein, K. Eliceiri, P. Tomancak, A. Cardona, Nat. Methods 2012, 9, 676.

