## Supporting Information for "Dual-Enzyme Nanomotors Cross and Remodel the Vitreoretinal Interface to Support Intravitreal mRNA-LNP Delivery within the Retina"

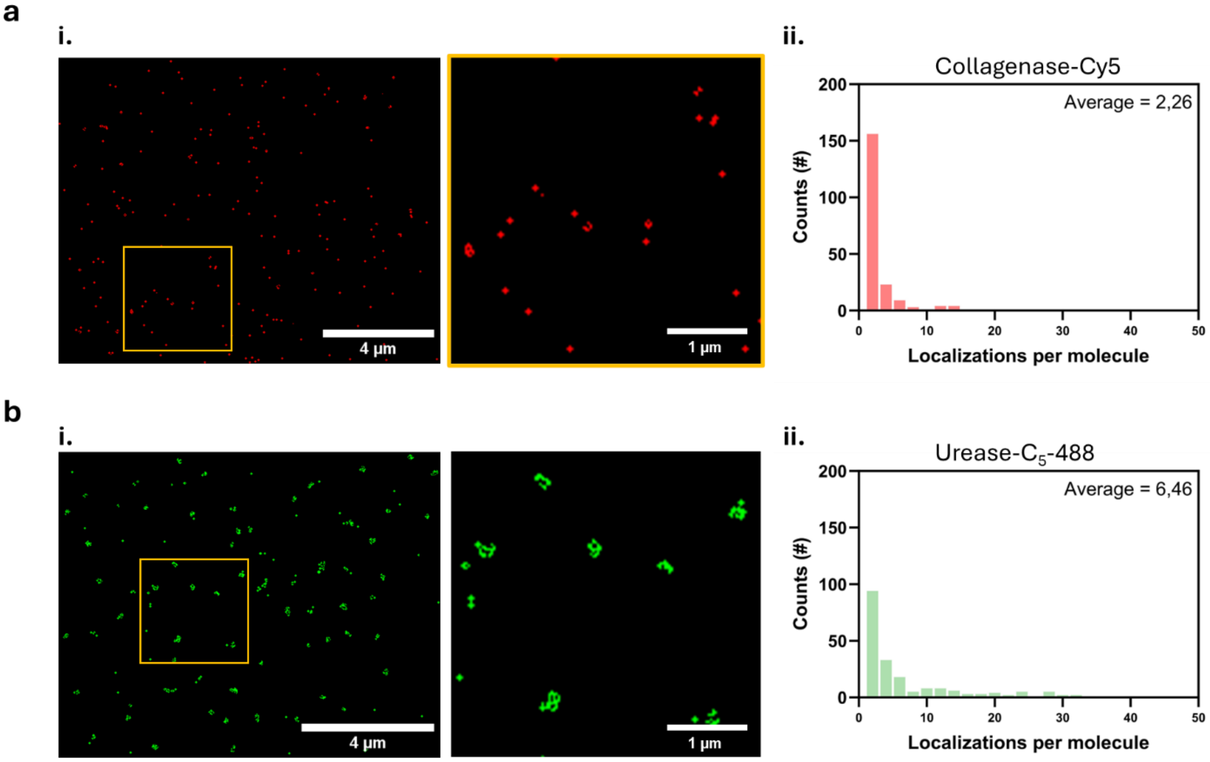


**Figure S1. dSTORM calibration of labeled free enzyme molecules.** Representative dSTORM reconstructions of free a) collagenase-Cy5 and b) urease-Alexa Fluor 488. For both enzymes, panels (i) show low-magnification super-resolution images of dispersed single molecules, whereas panels (ii) show magnified views of the regions highlighted in yellow. The histograms on the right display the distribution of localization events per molecule used for dSTORM-based calibration. The mean number of localizations per molecule was 2.26 for collagenase-Cy5 and 6.46 for urease-Alexa Fluor 488. These calibration values were used to estimate the number of collagenase and urease molecules bound per nanoparticle in the nanomotor formulations. Scale bars: 4 µm in (i) and 1 µm in (ii).

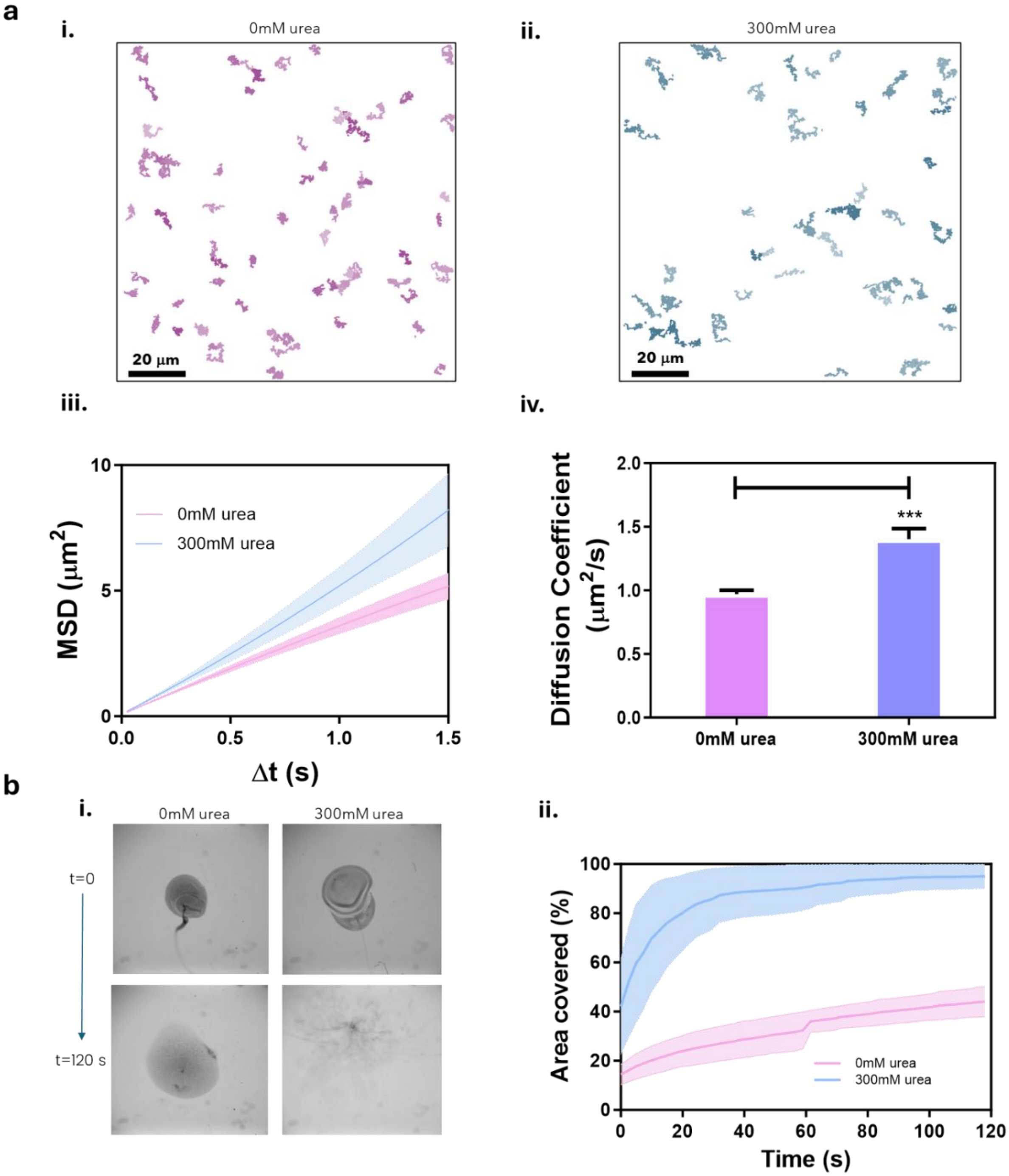


**Figure S2. Motion analysis of Col/Ur NMs.** a) Single particle motion: representative tracking trajectories of the NMs during 15s (i) in the absence and (ii) presence of 300mM urea in PBS; (iii) NMs MSD ($N > 100$, error bars represent s.e.m.); iv) diffusion coefficient of NMs obtained by optical tracking ($N > 100$; error bars represent s.e.m.). b) Analysis of swarming behavior. (i) Snapshots of NMs populations in PBS (left side) and 300 mM urea in PBS (right side) at the indicated time points (0 and 120s), and (ii) analysis of the area covered by the NM cloud as a function of time.

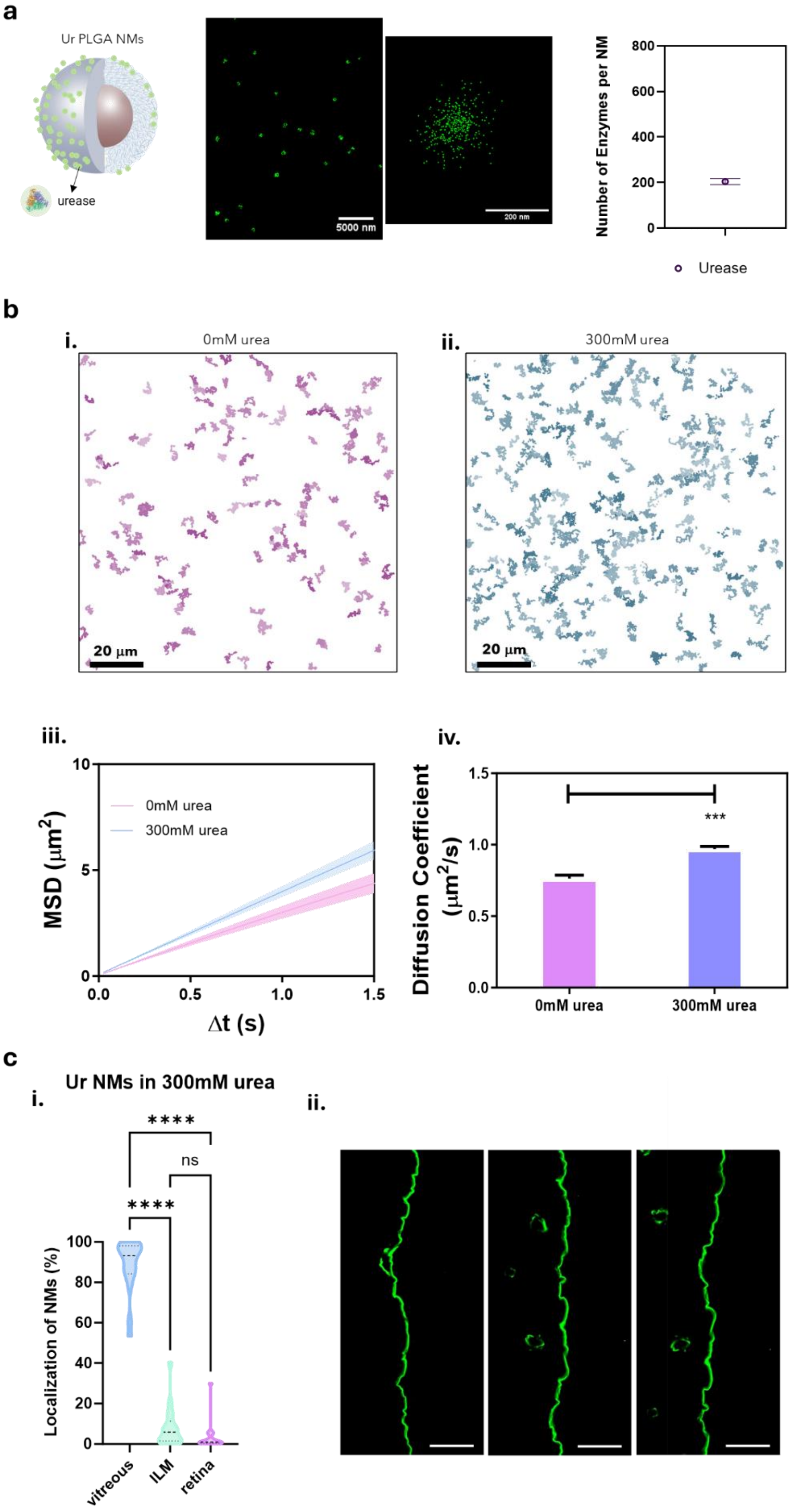


**Figure S3. Design and synthesis of urease PLGA nanomotors (Ur PLGA NMs).** 200 nm PLGA NPs were first coated with polyethyleneimine (PEI) to obtain PLGA@PEI, followed by activation of the amine groups by glutaraldehyde to form PLGA@glu, after which they were co-incubated in the presence of urease (3 mg/mL) to finally form Ur PLGA NMs. a) Ur NMs dSTORM image, zoom in on a single NM showing urease (green), and number of enzymes per NP (at least 20 NPs were analyzed). b) Single particle motion: representative tracking trajectories of the NMs during 15s (i) in the absence and (ii) presence of 300mM urea in PBS; (iii) NMs MSD ($N > 100$, error bars represent s.e.m.); iv) diffusion coefficient of NMs obtained by optical tracking ($N > 100$; error bars represent s.e.m.). c) (i) Quantification of the distribution of NMs into the different regions of the explant (retina, ILM, or vitreous) in the presence of 300mM urea in PBS for injections of NMs at 0.9 mg/mL ($N > 20$ cryosections). Statistical significance (two-way ANOVA, with multiple comparisons) is indicated when appropriate ($*p < 0.05$, $**p < 0.01$, $***p < 0.001$, $****p < 0.0001$). (ii) Degradation of ILM. Representative cryosection images (green channel only) of bovine retinal explants after administration of Ur NMs at 0.9 mg/mL in the presence of 300 mM urea in PBS. Scale bar = 20 μm.

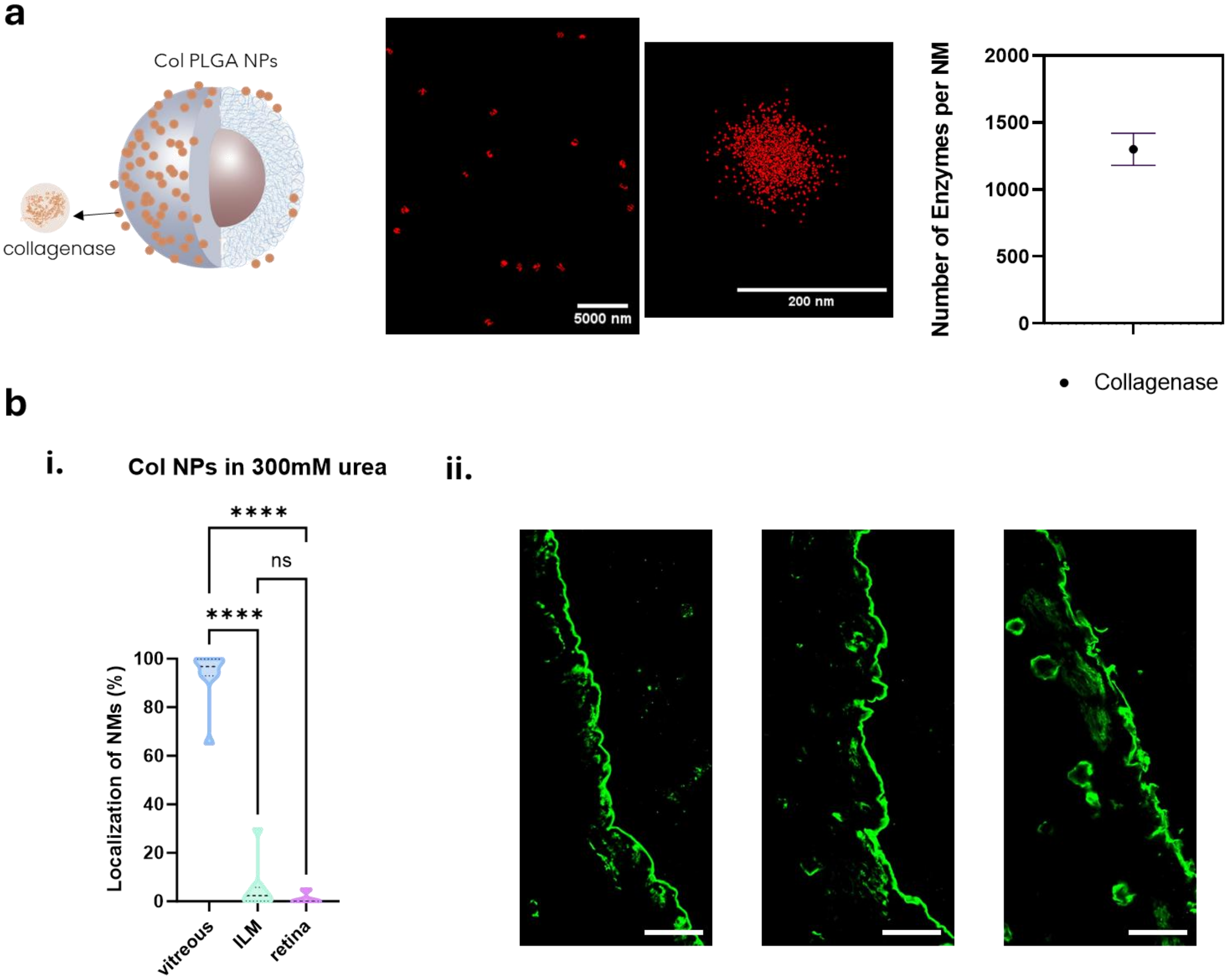


**Figure S4. Design and synthesis of collagenase PLGA nanoparticles (Col PLGA NPs).** 200 nm PLGA NPs were first coated with polyethyleneimine (PEI) to obtain PLGA@PEI, followed by activation of the amine groups by glutaraldehyde to form PLGA@glu, after which they were co-incubated in the presence of collagenase (5 mg/mL) to finally form Col PLGA NPs. a) Col NPs dSTORM image, zoom in on a single NP showing collagenase (red), and number of enzymes per NP (at least 20 NPs were analyzed). b) (i) Quantification of the distribution of Col NPs into the different regions of the explant (retina, ILM, or vitreous) in the presence of 300mM urea in PBS for injections of Col NPs at 0.9 mg/mL ($N > 20$ cryosections). Statistical significance (two-way ANOVA, with multiple comparisons) is indicated when appropriate ($*p < 0.05$, $**p < 0.01$, $***p < 0.001$, $****p < 0.0001$). (ii) Degradation of ILM. Representative cryosection images (green channel only) of bovine retinal explants after administration of Col NPs at 0.9 mg/mL in the presence of 300 mM urea in PBS. Scale bar = 20 μm.

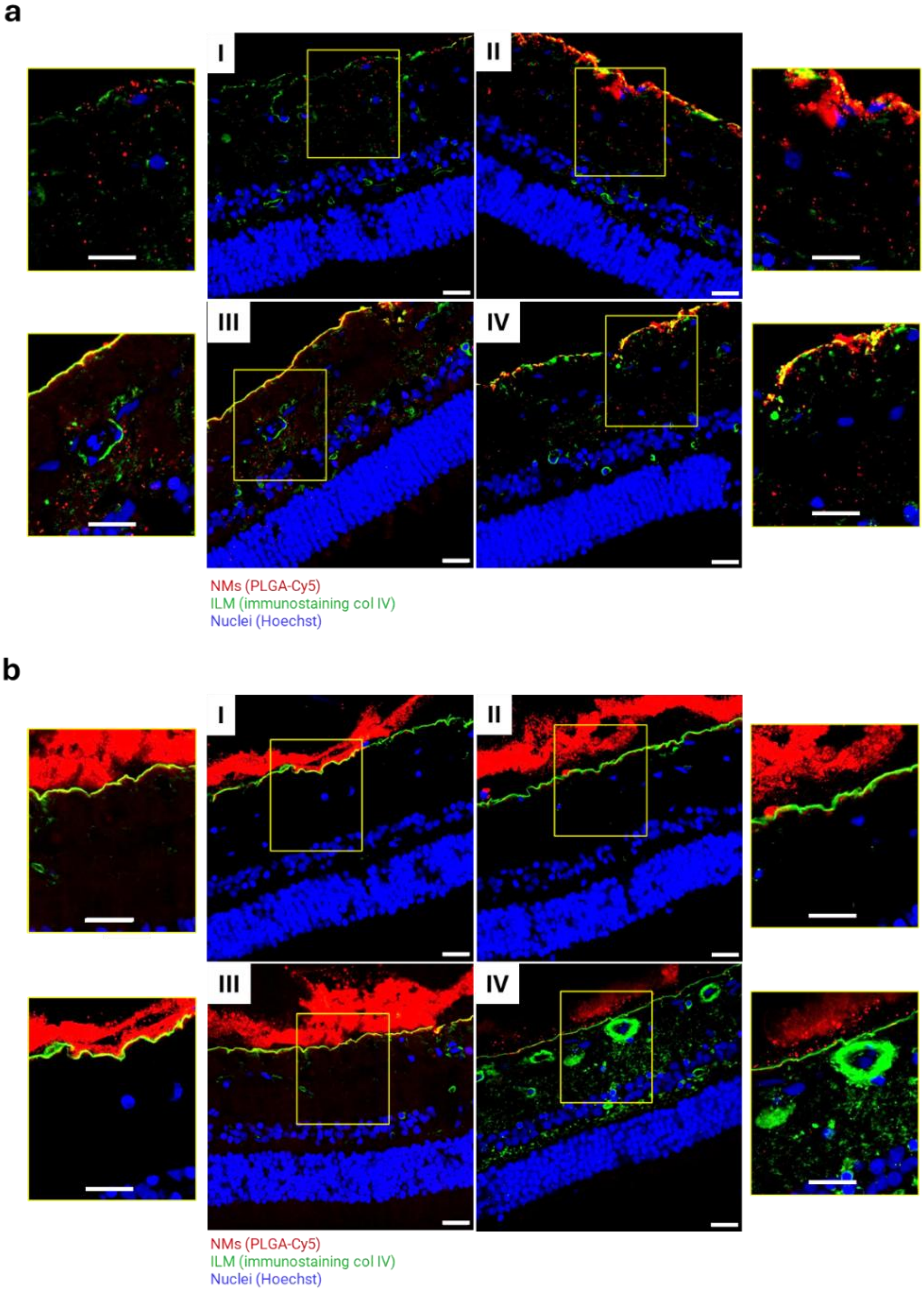


**Figure S5. *Ex vivo* characterization of the ILM crossing capabilities of Col/Ur NMs (0.9 mg/mL) in bovine vitreoretinal explants.** 0.9 mg/mL of NMs a) in the presence of 300mM urea or b) 0mM urea in PBS. Cryosections were stained with Hoechst to visualize the nuclei (blue), immunostained for Collagen IV (green) to show the ILM as well as retinal blood vessels. NMs were prepared by encapsulating Cy5 in the PLGA core to make them fluorescent (red). The scale bar represents in every case 20 μm.

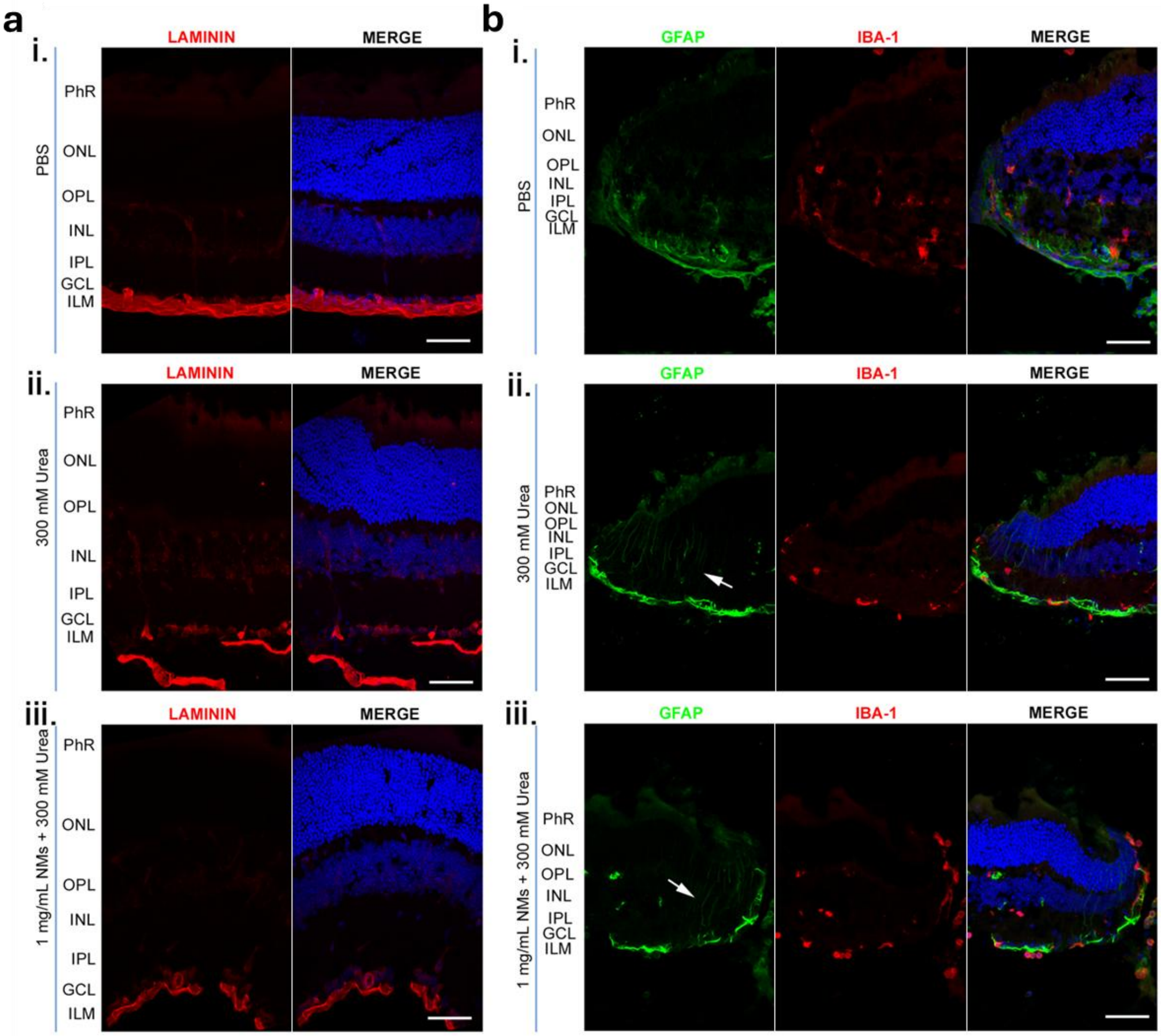


**Figure S6**: ***In vivo* characterization of the ILM degradation capabilities and inflammatory response of Col/Ur NMs in mouse retinas (48h after treatment).** a) Representative immunofluorescent images of retinas collected 48h after treatment: Laminin (red, staining ILM) after administration of PBS (i, negative control), 300 mM urea in PBS (ii) and 1 mg/mL Col/Ur NMs in the presence of 300mM urea in PBS (iii), showing generation of holes in ILM after treatment with urea and Col/Ur NMs. b) Increased inflammation levels were observed after administration of 300 mM urea in PBS (ii) and moderate increase after treatment with 1 mg/mL Col/Ur NMs in the presence of 300 mM urea in PBS (iii), as showed by increased GFAP immunoreactivity of Müller cells (in green, white arrows), as well as IBA-1-positive microglia (IBA-1, in red). In all images, cell nuclei were counterstained with DAPI (blue). Scale bar 50 μm. PhR – photoreceptor outer segment, ONL - outer nuclear layer, OPL – outer plexiform layer, INL – inner nuclear layer, IPL – inner plexiform layer, GCL – ganglion cell layer, ILM – inner limiting membrane.

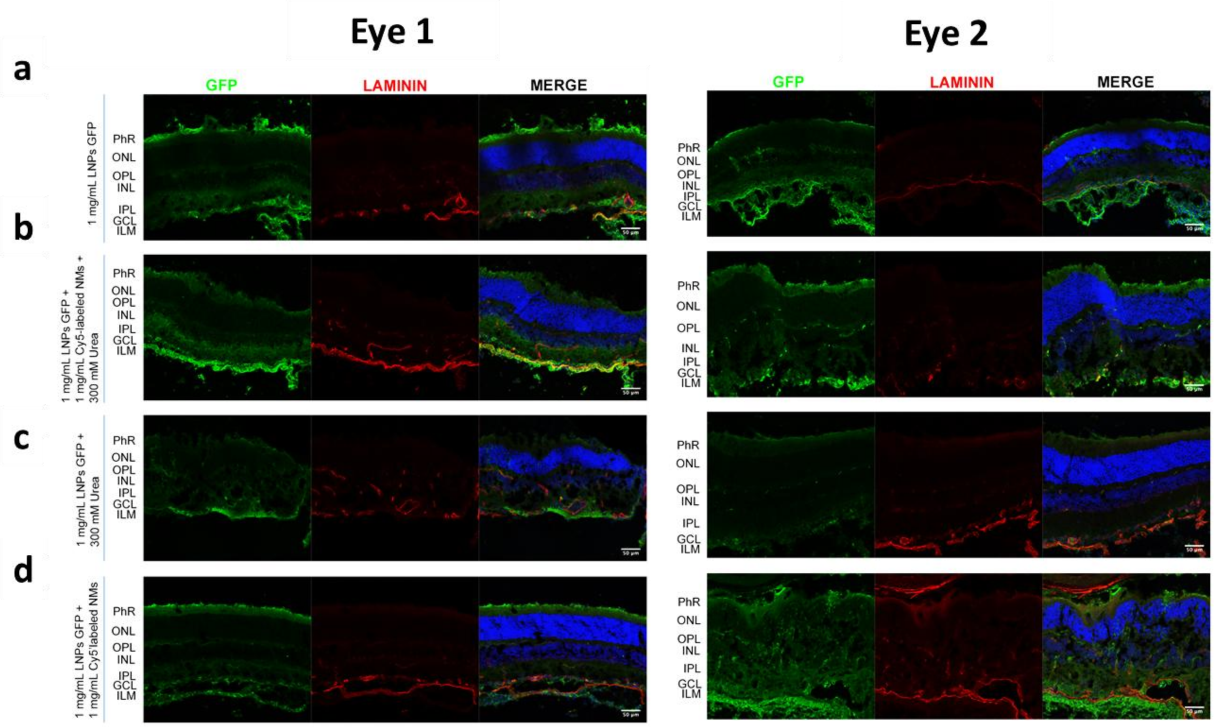


**Figure S7. Representative confocal images of retinal cryosections from additional eyes in the treatment groups shown in Figure 8c(ii–v):** a) GFP mRNA-loaded LNPs, b) GFP mRNA-loaded LNPs combined with Cy5-labeled Col/Ur NMs and 300 mM urea, c) GFP mRNA-loaded LNPs with 300 mM urea, and d) GFP mRNA-loaded LNPs combined with Cy5-labeled Col/Ur NMs without urea. GFP expression is shown in green as a reporter of retinal transfection, laminin staining is shown in red to delineate the ILM, and nuclei are counterstained with DAPI in blue. Scale bars: 50 μm. PhR, photoreceptor region; ONL, outer nuclear layer; OPL, outer plexiform layer; INL, inner nuclear layer; IPL, inner plexiform layer; GCL, ganglion cell layer; ILM, inner limiting membrane.
